# FBP1 Integrates Microbial and Metabolic Signals to Safeguard Regulatory t Cell identity in Lupus

**DOI:** 10.64898/2026.12.16.774591

**Authors:** Simone Caielli, Uthra Balaji, Preetha Balasubramanian, Marina Silva Santos, Avinash S. Mahajan, Asa Thibodeau, Juan F. Rodriguez-Alcazar, Owen Larosiliere, Jeanine Baisch, Cynthia Smitherman, Lynnette Walters, Hana Moosa, Blake Baay, Julie M. Fuller, Lorien A. Nassi, Elizabeth Sloan, Duygu Ucar, Jacques F. Banchereau, Tracey Wright, Jinghua Gu, Virginia Pascual

## Abstract

Altered regulatory T (Treg) cell numbers and impaired suppressive function have been reported in systemic lupus erythematosus (SLE), but the contribution of lineage instability remains unclear. Here, we identify an SLE-like (SL) naïve Treg (nTreg) endotype in pediatric SLE associated with increased disease activity (DA) and activation-induced conversion into Th2-like/cytotoxic Ex-Tregs. SL nTregs exhibit reduced fructose-1,6-bisphosphatase 1 (FBP1) expression, leading to phosphocholine (PhCh) accumulation and STAT5 phosphocholination, an unconventional modification that impairs STAT5 binding to the LRRC32 (encoding GARP) enhancer. The resulting loss of GARP-dependent autocrine TGF-β signaling destabilizes FOXP3 expression and Treg identity. Upstream, we found that toll-like receptor 5 (TLR5) signaling represses FBP1 through a class IIa histone deacetylase-dependent mechanism implicating histone deacetylase 9 (HDAC9), which is counteracted by Hedgehog (Hh) signaling. We identified this SL program in Tregs from lupus nephritis (LN) kidneys, linking circulating Treg instability to inflamed tissues. Together, these findings uncover a choline (Ch) metabolic pathway governing human Treg lineage stability and establish a mechanistic link between microbial sensing, metabolic dysregulation, and Treg dysfunction in SLE.

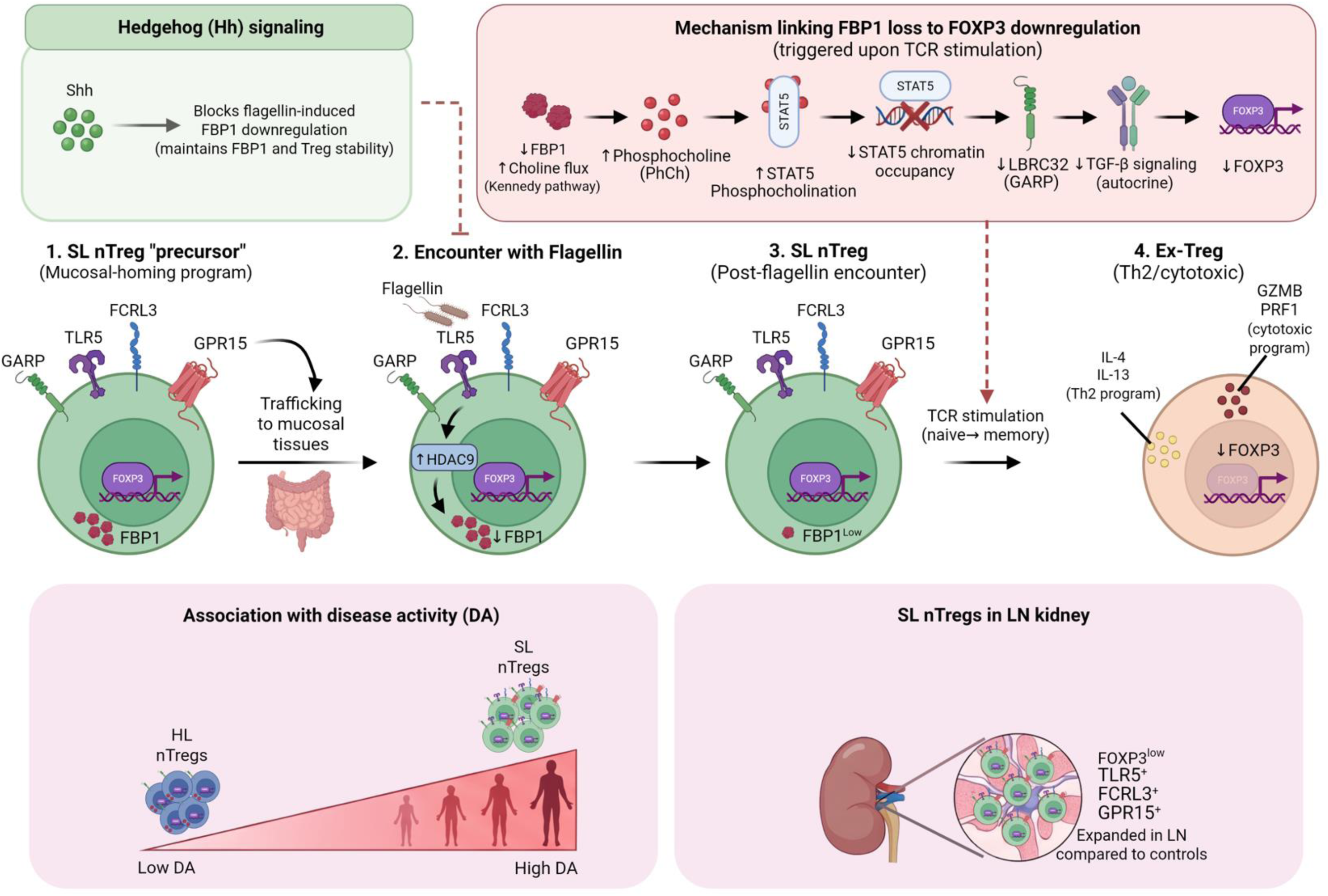
Graphical Abstract.

## INTRODUCTION

Systemic lupus erythematosus (SLE) is a multisystem autoimmune disease that predominantly affects women of childbearing age and can damage diverse organs, including the skin, joints, kidneys, and central nervous system. SLE is clinically and molecularly heterogeneous, but B cells and type I interferons (IFNs) are central mediators of disease pathogenesis^1,2^. Although novel therapies targeting CD20 or IFNAR1 have improved clinical outcomes, disease control remains incomplete, particularly in patients with lupus nephritis (LN) ^3,4^. More recently, early clinical studies of chimeric antigen receptor (CAR) T-cell therapies targeting CD19 have reported sustained drug-free remission in patients with refractory SLE^5–8^. Although promising, these findings remain preliminary and require validation in larger, controlled studies. Thus, despite recent therapeutic advances, identifying major drivers of disease pathogenesis in individual patients, particularly those with LN, remains a major unmet clinical need.

Regulatory CD4⁺ T (Treg) cells are a subset of CD4⁺ T cells that play a key role in maintaining immune homeostasis. FOXP3 is essential for establishing and maintaining Treg lineage identity^9^, and its deficiency causes severe lymphoproliferation and systemic autoimmunity in mice and humans^10^. However, the requirement for sustained FOXP3 expression is context dependent, becoming particularly important for preserving Treg identity during activation and inflammation^11^. Under inflammatory conditions, Treg cells exhibit plasticity and may lose FOXP3 expression while acquiring lineage-defining transcription factors, thereby giving rise to Ex-Tregs^12^. Ex-Tregs have been identified in several mouse models of disease, including type 1 diabetes^13^, experimental autoimmune encephalomyelitis^14^, arthritis^15^, and atherosclerosis^16^. Ex-Tregs were reported to express either RORγt and produce IL-17A^13,17,18^, or T-bet and produce IFN-γ^14,19^, or Bcl6 together with CXCR5 and acquire a Tfh-like phenotype^20,21^, or GATA3 and produce IL-4 and IL-13^22–24^. This heterogeneity of Ex-Treg phenotypes suggests that their differentiation is shaped by the inflammatory milieu and may reflect context-dependent functional reprogramming rather than a single, uniform lineage trajectory^25^. In SLE, we^26^ and others^27,28^ have reported altered Treg numbers and impaired suppressive function, implicating Treg dysfunction in disease pathogenesis. However, whether these abnormalities involve Treg lineage instability and emergence of Ex-Tregs, and the mechanisms underlying this process, remain unknown.

Metabolic enzymes are increasingly recognized as key regulators of T-cell fate and function. The glycolytic enzyme GAPDH can bind cytokine transcripts such as IFNG and suppress their translation when not engaged in glycolysis, thereby directly coupling metabolic activity to effector T-cell function^29^. More broadly, metabolic enzymes can translocate to the nucleus, interact with transcriptional regulators, regulate RNA stability, or modulate chromatin accessibility, thereby controlling cell-state transitions independently of their canonical metabolic activities^30^. These observations have established metabolic enzymes as signaling hubs that integrate environmental and metabolic cues with transcriptional programs to shape immune cell differentiation and function. Fructose-1,6-bisphosphatase 1 (FBP1), a rate-limiting enzyme classically involved in gluconeogenesis and glucose homeostasis, has similarly emerged as a multifunctional regulator of cellular function. Beyond its metabolic role, FBP1 has been reported to regulate signaling pathways and cell-fate decisions in several biological contexts, particularly in cancer^31^. FBP1 has also been implicated in immune-cell biology, where it has been shown to influence the metabolic fitness and effector functions of NK cells^32^ and other immune cell populations^33–35^. However, the contribution of FBP1 to Treg differentiation and function has not been reported.

Here, we identified two transcriptionally distinct blood nTreg states that define mutually exclusive molecular endotypes of pediatric SLE. Patients exhibited either a healthy-like (HL) endotype, characterized by naïve Tregs (nTregs) that closely resembled those from healthy donors (HDs), or an SLE-like (SL) endotype, characterized by nTregs that, upon activation, exhibited FOXP3 instability, impaired suppressive function, and acquisition of a Th2-like/cytotoxic phenotype. Mechanistically, we uncovered an unexpected role for FBP1 in safeguarding human Treg lineage identity and identified a previously unrecognized link between choline (Ch) metabolism and transcriptional regulation. Importantly, the SL endotype was associated with increased disease activity (DA), and SL-like nTregs were identified in the kidneys of patients with active LN. Together, these findings challenge the conventional view of Treg dysfunction in SLE as primarily reflecting numerical or functional deficiencies, revealing instead that metabolic dysregulation redirects Tregs toward potentially pathogenic effector cell fates and providing a mechanistic basis for patient stratification.

## RESULTS

### SL nTregs undergo activation-induced lineage instability

Our recent scRNA-seq analysis of sorted blood CD4⁺ T cells from SLE patients and HDs revealed defects within the Treg compartment, including reduced suppressive capacity of both nTregs and memory Tregs (mTreg) in a subset of patients^26^. Because nTregs serve as precursors for mTregs^36^, we focused our analysis on this subset. To characterize transcriptional heterogeneity among SLE nTregs, we performed pseudobulk differential gene expression analysis on the nTreg subcluster derived from our published CD4⁺ T-cell dataset^26^. This analysis identified two distinct patient endotypes among individuals with SLE. In the healthy-like (HL) endotype, nTregs (designated HL nTregs) exhibited a transcriptional program that closely resembled that of HD nTregs. In contrast, patients with the SLE-like (SL) endotype harbored nTregs (designated SL nTregs) with a markedly divergent transcriptional program with 1,150 significantly differentially expressed genes (DEGs; P < 0.05) compared with HD nTregs (**Figure 1A**). Principal component analysis (PCA) demonstrated that SL nTregs segregated from both HL and HD nTregs primarily along PC2 (**Figure S1A**), consistent with a distinct transcriptional state. FOXP3, the lineage-defining transcription factor required for Treg development and suppressive function^37,38^, together with the Treg-associated transcription factors IKZF2 (Helios)^39^ and IKZF4 (Eos)^40^, was expressed at comparable levels in HL, SL, and HD nTregs (**Figures S1B and S1C**). Together, these findings indicate that the distinct SL transcriptional program arises despite preservation of the core Treg lineage-defining transcriptional network.

**Figure 1.**
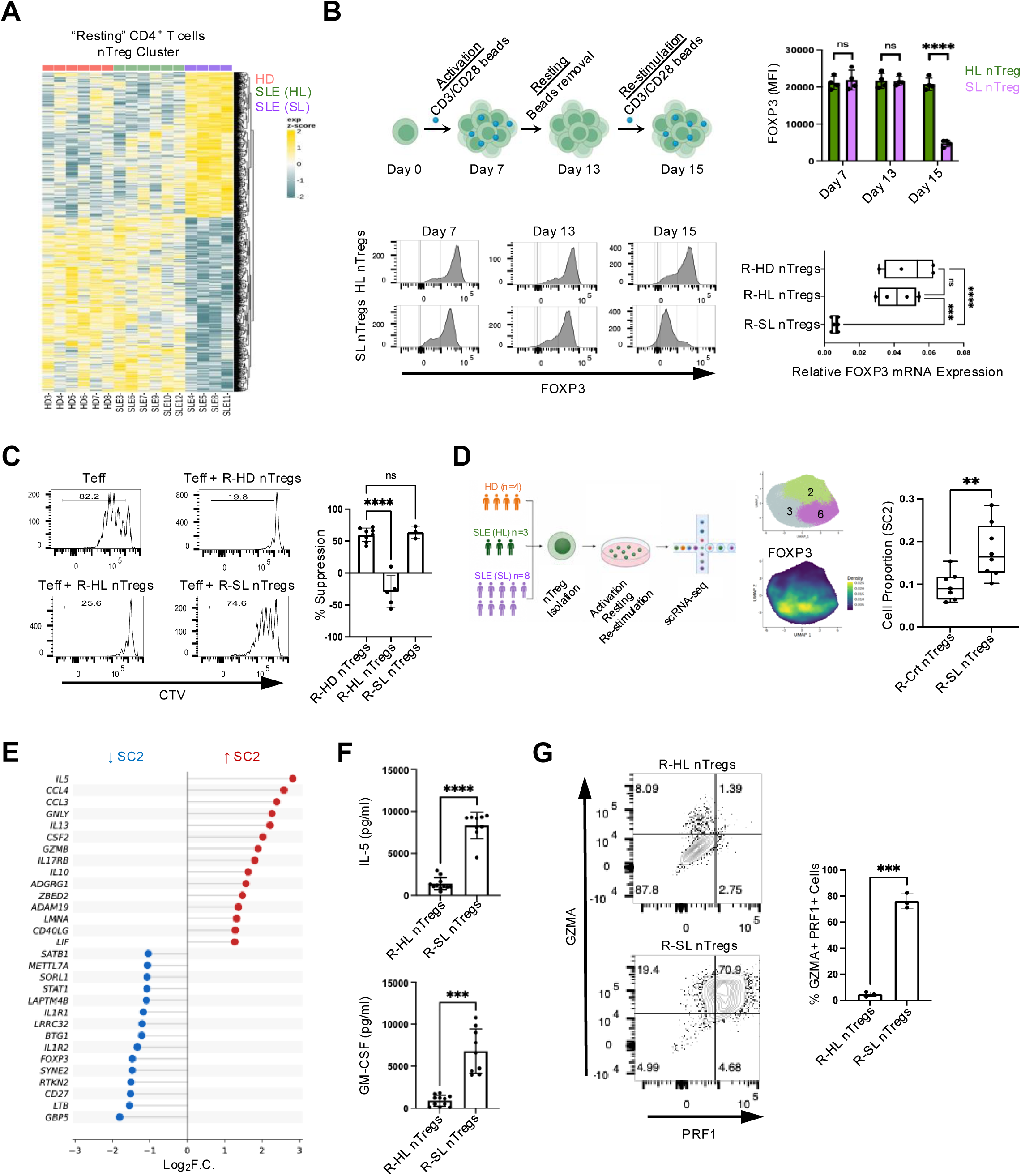
SL nTregs undergo activation-induced lineage instability and acquire a Th2/cytotoxic Ex-Treg phenotype. **(A)** Heatmap of differentially expressed genes (DEGs) in the nTreg subcluster from the “resting” blood CD4⁺ T-cell scRNA-seq dataset, comparing healthy donors (HDs) with SLE patients classified as healthy-like (HL) or SLE-like (SL). **(B)** Top left, experimental scheme for in vitro differentiation of sorted nTregs: cells were activated with anti-CD3/CD28 and IL-2 for 7 days, rested in IL-2 until day 13, and restimulated for 48 hr. Bottom left, representative flow cytometry histograms of FOXP3 expression at the indicated time points in HL and SL nTregs. Top right, quantification of FOXP3 protein expression (MFI: Median Fluorescence Intensity; Welch’s t-test). Bottom right, relative FOXP3 mRNA expression in restimulated HD (R-HD), HL (R-HL), and SL (R-SL) nTregs (one-way ANOVA). **(C)** Representative CellTrace Violet (CTV) dilution profiles of CD4⁺ effector T cells (Teff) cultured alone or with R-HD, R-HL, or R-SL nTregs, with quantification of suppression (one-way ANOVA). **(D)** Experimental workflow for scRNA-seq analysis of restimulated nTregs from HDs (n = 4), HL patients (n = 3), and SL patients (n = 8); UMAP showing FOXP3 expression within MKI67^low^ subclusters (SC2, SC3, SC6) and quantification of the proportion of cells assigned to SC2 in R-control (R-HD and R-HL) versus R-SL nTregs (Welch’s t-test). **(E)** Top 15 up– and downregulated DEGs in SC2 compared with SC3 and SC6. **(F)** IL-5 and GM-CSF concentrations in supernatants from R-HL and R-SL nTregs (Welch’s t-test). **(G)** Representative flow cytometry plots and quantification of GZMA⁺ PRF1⁺ cells in R-HL and R-SL nTregs (Welch’s t-test). *P < 0.05, **P < 0.01, ***P < 0.001, ****P < 0.0001; ns, not significant.

We next focused on HL and SL nTregs, as HL nTregs were transcriptionally similar to those from HDs (**Figure 1A**). Comparative analysis revealed substantial transcriptional divergence between HL and SL nTregs, with 218 genes downregulated and 153 genes upregulated in SL cells (P < 0.05). SL nTregs displayed broad transcriptional changes affecting multiple pathways relevant to Treg biology, including increased expression of gut-homing and microbiome-associated receptors (GPR15^41–43^, FCRL3^44^, and TLR5^26^) and altered expression of metabolic enzymes (FBP1^31^ and IDH1^45^), immunoregulatory receptors (PDCD1, TIGIT, BTLA and CTLA4) and regulators implicated in Treg stability (AREG^46^, ID2^47^, ID3^48^, and HDAC9^49^) (**Figure S1D**), prompting us to investigate whether SL nTregs exhibit impaired lineage stability during differentiation into mTregs.

To address this question, we isolated highly pure nTregs^36,50,51^, as confirmed by comparable TSDR demethylation^52^ across HD, HL, and SL nTregs (**Figures S1E and S1F**). To model the naïve-to-memory Treg transition in vitro, sorted nTregs were activated with CD3/CD28 microbeads and IL-2 for 7 days, rested in IL-2 for 6 days, and subsequently restimulated for 48 hr (**Figure 1B**). HL and SL nTregs expanded to a similar extent, reaching an average expansion of ∼40-fold by day 13 (**Figure S1G**), indicating no overt differences in their capacity to expand under these culture conditions. As FOXP3 is the master regulator of Treg identity and lineage stability^37,38^, we monitored its expression throughout the differentiation process. Whereas HL nTregs maintained stable FOXP3 expression following activation, resting, and re-stimulation, SL nTregs displayed a selective loss of FOXP3 that emerged only after re-stimulation (**Figure 1B**). Consistent with the flow cytometry data, RT-qPCR confirmed significantly reduced FOXP3 mRNA expression in restimulated SL (R-SL) nTregs, indicating transcriptional downregulation (**Figure 1B**). Human FOXP3 is expressed as two major isoforms generated by alternative splicing: full-length FOXP3 and FOXP3Δ2, which lacks exon 2^53,54^. Both isoforms were reduced in R-SL nTregs (**Figure S1H**). Furthermore, while R-HL nTregs efficiently suppressed CD4⁺ Teff proliferation, R-SL nTregs exhibited a profound loss of suppressive function despite comparable recovery from the cocultures (**Figures 1C and S1I**). Together, these findings identify SL nTregs as a disease-associated nTreg state that undergoes activation-induced lineage destabilization and functional impairment.

### SL nTregs Differentiate into Th2-like/cytotoxic Ex-Tregs

Because stable FOXP3 expression is required to maintain Treg identity^38^, we asked whether R-SL nTregs acquire features of Ex-Tregs^12^. We therefore performed scRNA-seq on nTregs from four HDs, three patients with the HL endotype, and eight patients with the SL endotype following re-stimulation (**Figure 1D**). This analysis identified seven transcriptionally distinct subclusters (SCs). Four subclusters (SC0, SC1, SC4, and SC5) were characterized by high expression of MKI67 and other cell cycle-associated genes, consistent with actively proliferating cells (**Figure S2A**). MKI67^high^ cells were present at comparable frequencies in R-Ctrl (R-HD and R-HL nTregs) and R-SL nTregs (**Figure S2B**). Their transcriptomes were dominated by cell cycle-related programs, with significant enrichment of hallmark E2F targets and G2-M checkpoint signatures in SC0, SC1, SC4, and SC5 and depletion in SC2, SC3, and SC6 (**Figure S2C**). Because these proliferative programs could obscure functionally relevant differences between groups, subsequent analyses focused on the MKI67^low^ clusters (SC2, SC3, and SC6) to resolve cell-state differences independently of proliferation.

SC2 was enriched in R-SL nTregs and exhibited reduced expression of core Treg lineage genes, including FOXP3 and IKZF2, relative to SC3 and SC6 (**Figures 1D and S2D**). Consistent with reduced FOXP3 activity, FOXP3-regulated genes^55^ were differentially expressed in SC2. Genes positively regulated by FOXP3 (CTLA4, FOXO1, FOXP1, IL1R1, IL1R2, RUNX1, and IKZF2) were downregulated, whereas FOXP3-repressed genes (CREM, ID2, FASLG, RNF125, and RUNX2) were upregulated (**Figure S2E**). Interestingly, although SC2 lacked the broad proliferative signature observed in MKI67^high^ SCs, it selectively upregulated genes involved in DNA replication and G1/S-phase progression (**Figure S2F**). This transcriptional profile was accompanied by increased EdU incorporation in R-SL nTregs, confirming enhanced entry into S phase (**Figure S2G**). SC2 was further characterized by reduced expression of genes required for Treg lineage identity and suppressive function, including LRRC32, IL1R2, and BTG1 (**Figure 1E**).

Interestingly, SC2 displayed marked upregulation of canonical Th2-associated genes, including IL5, IL13, CSF2, IL10, CCL3, CCL4, and IL17RB, together with enrichment of “type 2 immune response”, “IL-25/IL-17RB signaling”, and “Th2 cytokine program” pathways (**Figures 1E and S2H**), consistent with the established conversion of FOXP3-deficient Tregs into Th2-like Ex-Tregs^10,23,24,56^. In line with this, unbiased gene set enrichment analysis of canonical T-helper lineage signatures revealed significant enrichment of the Th2 program, whereas Tfh, Th1, and Th17 signatures were not significantly enriched, and the core Treg program was significantly depleted (**Figure S2I**). Accordingly, R-SL nTregs exhibited increased production of IL-5, IL-13, and GM-CSF, upregulation of the Th2 master regulator GATA3, and enhanced STAT6 phosphorylation, further supporting their acquisition of a Th2-like phenotype (**Figures 1F and S2J–S2L**).

In parallel with acquisition of a Th2 phenotype, SC2 exhibited coordinated downregulation of genes involved in endolysosomal function, including LITAF, PSAP, CD68, CTSA, ATP6V0A1, NPC1, LGMN, ACP5, TPP1, NPC2, CTSS, and LAPTM4B, a pathway previously implicated in maintaining Treg stability^57^ (**Figure S2M**). Concomitantly, SC2 progressively acquired a cytotoxic program, marked by increased expression of PRF1, GZMA, GZMB, GNLY, NKG7 and RAB27A^58^ and validated by flow cytometry (**Figures 1E, 1G, S2I and S2M**). Notably, interferon-stimulated genes (ISGs) were downregulated in SC2 (**Figure S2N**), indicating that acquisition of this transcriptional state is not associated with enhanced IFN signaling. Collectively, these findings demonstrate that activation-induced destabilization of SL nTregs is characterized by coordinated loss of the Treg transcriptional program and acquisition of Th2-like/cytotoxic features.

### FBP1 Maintains Treg Lineage Stability

Having established the activation-dependent emergence of an Ex-Treg-like state in SL nTregs, we next sought to identify molecular regulators underlying their lineage destabilization. To this end, we analyzed paired scRNA-seq datasets generated from CD4⁺ T cells from the same donors either at steady state (“Resting”) or following 24 hr of anti-CD3/CD28 stimulation (“Activated 24h”). We performed donor-level pseudobulk differential expression analysis comparing HL and SL nTregs within each activation state (**Figure S3A**). Notably, nTregs from donors classified as SL based on their resting nTreg transcriptional profile remained transcriptionally distinct from HL nTregs following activation (**Figure S3A**). Comparative analysis across both activation states identified FBP1, a gluconeogenic enzyme, as a candidate regulator, as it was among the most significantly downregulated genes in SL nTregs under both “Resting” and “Activated 24h” conditions (**Figures 2A and S3B**). In contrast, expression of other key glycolytic enzymes remained unchanged between HL and SL nTregs, indicating that FBP1 downregulation does not reflect a global alteration in glycolytic gene expression (**Figure S3C**).

**Figure 2.**
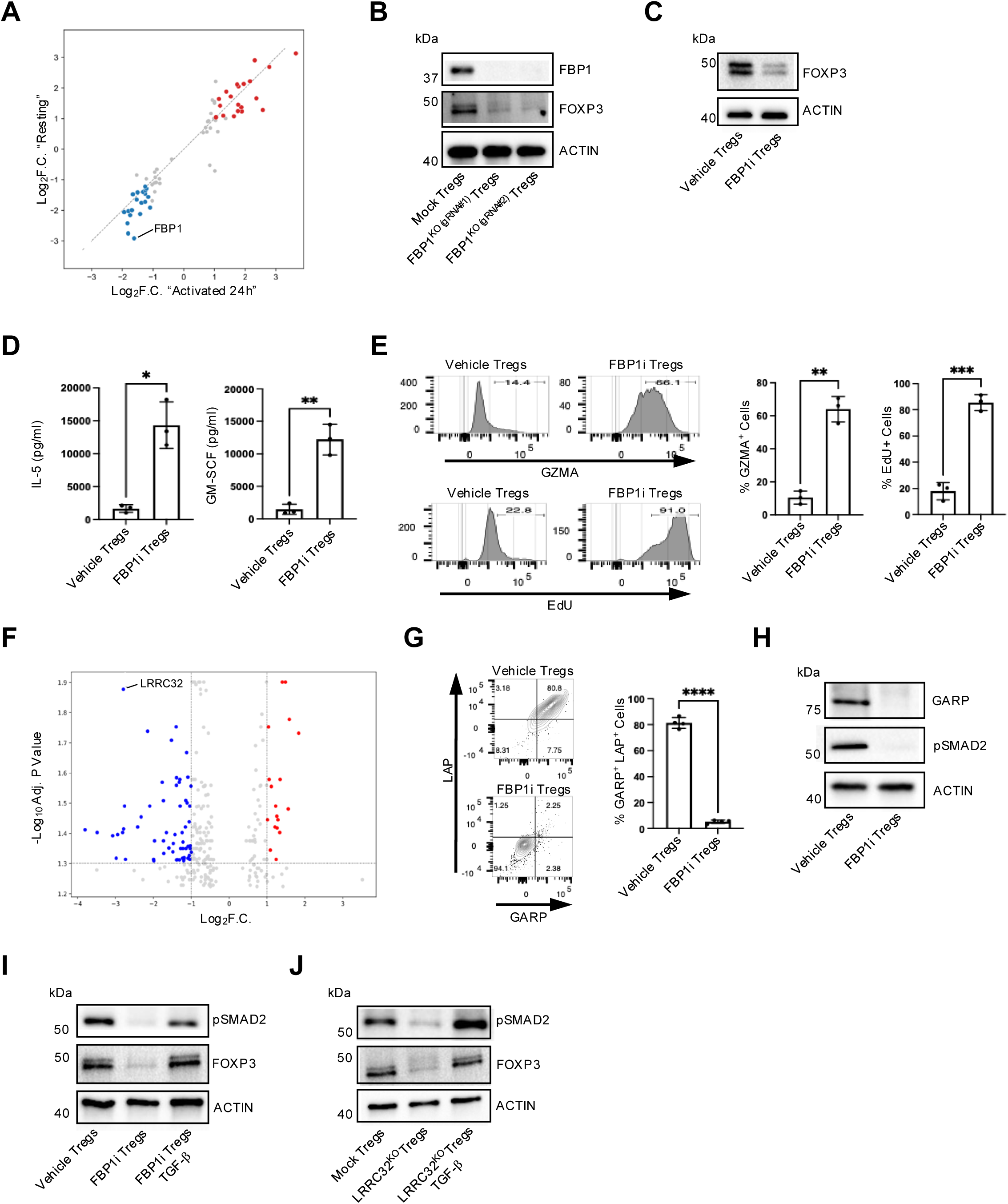
FBP1 maintains Treg lineage stability through GARP-dependent autocrine TGF-β signaling. **(A)** Comparison of donor-level pseudobulk differential gene expression between HL and SL nTregs in the paired “resting” and “activated 24h” CD4⁺ T-cell datasets; FBP1 is highlighted. **(B)** Immunoblot analysis of FBP1 and FOXP3 following CRISPR/Cas9-mediated FBP1 deletion. **(C)** Immunoblot analysis of FOXP3 in vehicle– and FBP1i-treated Tregs. **(D)** IL-5 and GM-CSF concentrations in supernatants from vehicle– and FBP1i-treated Tregs (Welch’s t-test). **(E)** Representative flow cytometry histograms showing GZMA expression and EdU incorporation in vehicle– and FBP1i-treated Tregs, with quantification of the percentage of GZMA⁺ and EdU⁺ cells (Welch’s t-test). **(F)** Volcano plot of differentially expressed genes identified by bulk RNA-seq after 18 hr of FBP1i; LRRC32 is highlighted. **(G)** Representative flow cytometry plots and quantification of surface GARP and LAP expression in vehicle– and FBP1i-treated Tregs (Welch’s t-test). **(H)** Immunoblot analysis of GARP and phosphorylated SMAD2 (pSMAD2) in vehicle– and FBP1i-treated Tregs. **(I)** Immunoblot analysis of pSMAD2 and FOXP3 in vehicle– or FBP1i-treated Tregs cultured in the presence or absence of exogenous TGF-β. **(J)** Immunoblot analysis of pSMAD2 and FOXP3 in mock or LRRC32-deficient Tregs cultured in the presence or absence of exogenous TGF-β. *P < 0.05, **P < 0.01, ***P < 0.001, ****P < 0.0001; ns, not significant.

FBP1 is a rate-limiting gluconeogenic enzyme that has emerged as a tumor suppressor in multiple cancers, where its loss promotes metabolic reprogramming, cellular proliferation, and disease progression through both enzymatic and non-enzymatic mechanisms^31^. Although FBP1 has been implicated in the control of immune cell functions^32,33^, its expression, regulation, and biological role in Tregs remain unknown. To determine whether FBP1 downregulation was specific to SL nTregs, we examined its expression across all naïve and memory CD4⁺ T-cell subsets identified in our published scRNA-seq analysis^26^. Although several non-Treg subsets showed a trend toward lower FBP1 expression in SL-endotype patients, only the TREG-0 (nTregs) subcluster exhibited a significant decrease (**Figure S4A**), indicating that FBP1 downregulation is largely restricted to nTregs.

Because loss of FBP1 has been associated with metabolic rewiring in both immune^32^ and non-immune cells^59^, and because metabolic alterations in Tregs have been linked to FOXP3 instability^60^, we next asked whether FBP1 loss directly promotes FOXP3 downregulation. We therefore used expanded HD nTregs (hereafter referred to as Tregs) as a surrogate model to investigate the consequences of FBP1 deletion, as these cells express readily detectable levels of FBP1 (**Figure S4B**). Both CRISPR/Cas9-mediated deletion and pharmacologic inhibition of FBP1 using a highly selective inhibitor^61^ (FBP1i) resulted in a marked reduction in FOXP3 protein and mRNA expression, indicating transcriptional downregulation of FOXP3 (**Figures 2B, 2C, S4C, S4D, and S4E**). Recapitulating the phenotype of R-SL nTregs, FBP1i-induced FOXP3 loss was accompanied by impaired suppressive function, increased production of Th2 cytokines, upregulation of cytotoxic molecules, and enhanced S-phase entry, while Treg viability remained unaffected (**Figures 2D, 2E, S4F, and S4G**). To define the temporal sequence of this reprogramming, we analyzed FOXP3, GATA3, and GZMA expression at 18, 36, 54, and 72 hr following FBP1i treatment. FOXP3 expression remained stable at 18 hr but declined significantly by 36 hr, whereas GATA3 and GZMA induction was delayed until 54 hr and peaked at 72 hr (**Figure S4H**). These findings identify FBP1 as a critical regulator of human Treg lineage stability by maintaining FOXP3 expression.

### FBP1 preserves FOXP3 expression through GARP-dependent autocrine TGF-β signaling

Given the established role of FBP1 in restraining glycolytic flux^32,59,62^, we first investigated whether FBP1i enhances glycolysis in Tregs. FBP1i significantly increased glycolytic activity, as evidenced by enhanced 2-NBDG uptake, increased lactate secretion, and elevated extracellular acidification rates (ECAR) following glucose addition (**Figures S5A and S5B**). Importantly, the increase in glycolysis was not accompanied by changes in oxidative phosphorylation (OXPHOS), as mitochondrial oxygen consumption rate (OCR), OXPHOS complex abundance, mitochondrial membrane potential (MMP), and mitochondrial reactive oxygen species (mtROS) levels were comparable between FBP1i-treated and control Tregs (**Figures S5C, S5D and S5E**). Together, these data indicate that FBP1i induces a hyperglycolytic metabolic state in Tregs without impairing mitochondrial function. Given that excessive glycolysis is associated with impaired Treg stability^63–67^, we next hypothesized that the enhanced glycolytic flux induced by FBP1i acts upstream of FOXP3 loss. However, inhibition of glycolysis with 2-deoxyglucose (2-DG) failed to restore FOXP3 expression in FBP1i-treated Tregs (**Figures S5F and S5G**), suggesting that FOXP3 loss occurs independently of enhanced glycolytic flux. Because increased glycolysis is associated with elevated lactate production which can promote histone lactylation^68^, we next investigated whether lactate-dependent chromatin remodeling contributes to FOXP3 destabilization. Immunoblot analysis revealed increased H3K18 lactylation in FBP1i-treated Tregs (**Figure S5H**). However, sodium lactate failed to reduce FOXP3 expression in vehicle-treated Tregs, and inhibition of lactate production with oxamate did not rescue FOXP3 in FBP1i-treated Tregs (**Figure S5I**). Together, these findings indicate that increased glycolytic flux does not drive FOXP3 loss following FBP1i.

To investigate the mechanisms linking FBP1i to FOXP3 downregulation, we performed bulk RNA-seq on Tregs following 18 hr of FBP1i treatment, before detectable loss of FOXP3 expression (**Figure S4H**), thereby capturing the early transcriptional changes that precede Treg destabilization. FBP1i-treated Tregs exhibited 289 differentially expressed genes (p < 0.05), including 77 upregulated and 212 downregulated transcripts (**Figure S5J**). This transcriptomic analysis revealed marked downregulation of LRRC32, encoding GARP, among the most significantly reduced transcripts (**Figure 2F**). GARP anchors latent TGF-β (LAP–TGF-β) at the Treg cell surface, sustaining an autocrine TGF-β–SMAD2/3 signaling circuit that reinforces Treg identity and FOXP3 expression^69–72^. Consistent with these transcriptional changes, the loss of both GARP and LAP in FBP1i-treated Tregs was confirmed at the protein level by flow cytometry and immunoblotting, with a significant reduction in SMAD2 phosphorylation (**Figures 2G and 2H**). In contrast, expression of other components of the TGF-β pathway, including TGFBR1 (ALK5), TGFBR2, integrins involved in latent TGF-β activation, and SMAD proteins, remained unchanged (**Figure S5K**). These findings indicate that FBP1i selectively disrupts the GARP–latent TGF-β axis rather than broadly impairing the TGF-β signaling machinery.

Previous studies have shown that FOXP3 promotes LRRC32 transcription^73^, raising the possibility that reduced GARP expression could simply occur secondary to FOXP3 destabilization. However, LRRC32 transcript and GARP protein levels declined rapidly, within 18 hr of FBP1i treatment, before FOXP3 downregulation (**Figures S5L and S5M**). These temporal dynamics instead support a mechanistic cascade in which early GARP loss disrupts autocrine TGF-β signaling, leading to reduced SMAD activation and subsequent destabilization of FOXP3 expression. Consistent with this model, supplementation with exogenous TGF-β prevented the loss of both SMAD2 phosphorylation and FOXP3 expression in FBP1i-treated cells (**Figure 2I**), indicating that the downstream TGF-β signaling machinery remains intact and that disruption of the GARP-dependent autocrine circuit is the primary defect. To directly test whether GARP loss is sufficient to recapitulate this phenotype, we genetically ablated LRRC32 in human Tregs (**Figure S5N**). LRRC32-deficient cells exhibited reduced surface LAP, diminished basal SMAD2 phosphorylation, and decreased FOXP3 expression, phenocopying the effects observed with FBP1i (**Figures 2J and S5N**). Importantly, addition of exogenous TGF-β restored SMAD2 phosphorylation and rescued FOXP3 expression in LRRC32-deficient cells (**Figure 2J**), demonstrating that loss of membrane-tethered latent TGF-β is the principal defect. Together, these findings identify GARP-dependent autocrine TGF-β signaling as a critical mechanistic link between FBP1 activity and FOXP3 stability.

### FBP1 regulates LRRC32 expression through STAT5 phosphocholination

Having identified GARP loss as the primary defect upstream of FOXP3 destabilization, we next asked how FBP1i downregulates LRRC32 transcription. STAT5 is a key mediator of LRRC32 transcription in human Tregs through its recruitment to a distal enhancer (dEnh) at the 11q13.5 locus^74^. Gene set enrichment analysis (GSEA) of Tregs treated for 18 hr with FBP1i revealed significant downregulation of the hallmark “IL-2/STAT5 signaling” gene set ( **Figure S6A**), suggesting impaired STAT5-dependent transcription. Consistent with this finding, a set of STAT5-regulated genes associated with Treg identity was coordinately downregulated (all adjusted P < 0.05), with LRRC32 showing the greatest reduction (log₂FC = −2.0) (**Figure S6B**). In contrast, T-cell signaling programs operating independently of STAT5, including PI3K/AKT/mTOR and Notch, were unaffected, while core Treg lineage-specification factors such as IKZF2, CTLA4, SATB1, and FOXO1 remained unchanged (**Figures S6B and S6C**). Together, these findings indicate that FBP1i selectively attenuates STAT5-dependent transcription, with LRRC32 among its most strongly affected targets. Genome-wide STAT5 CUT&RUN-seq revealed a global reduction in STAT5 chromatin occupancy (**Figure 3A**) while genome browser visualization showed reduced STAT5 occupancy accompanied by diminished H3K27ac enrichment, a hallmark of active transcription^74^, at the LRRC32 dEnh (**Figure 3B**). These observations were independently validated by CUT&RUN-qPCR (**Figure S7A**). Consistent with this locus-specific observation, FBP1i reduced both STAT5 occupancy and H3K27ac enrichment across ENCODE^75^-defined LRRC32 regulatory elements (REs) and, more broadly, at genomic regions co-occupied by STAT5 and H3K27ac, indicating widespread attenuation of STAT5-associated transcriptional activity (**Figures S7B and S7C**). Reduced STAT5 occupancy was also evident at canonical target loci such as IL2RA^76^ (**Figure S7D**); however, surface CD25 expression remained unchanged (**data not shown**), potentially reflecting redundant mechanisms regulating IL2RA expression^77^ and the slow turnover of CD25 protein^78^.

**Figure 3.**
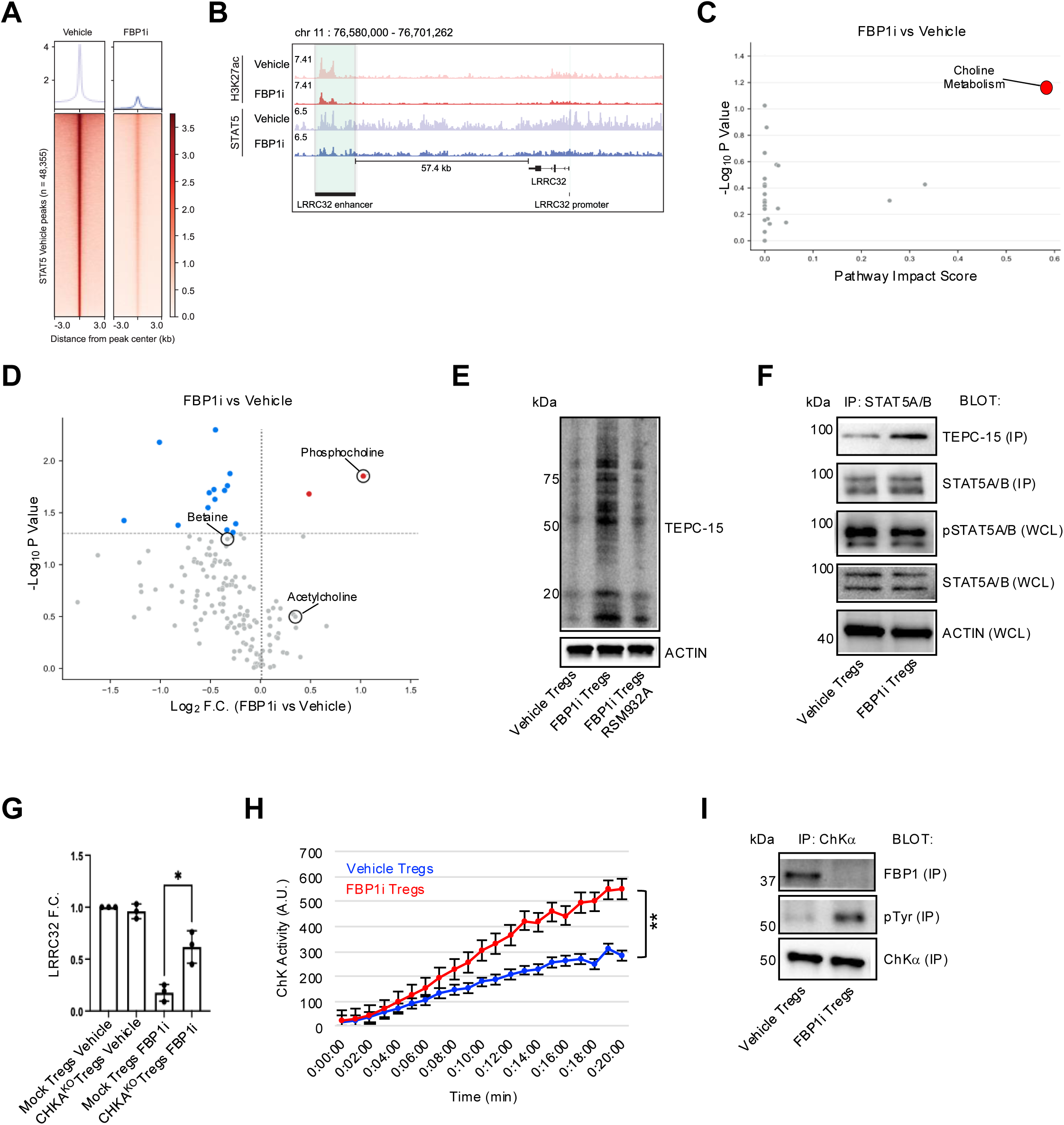
FBP1 regulates LRRC32 expression through Ch metabolism and STAT5 phosphocholination. **(A)** Heatmap of normalized genome-wide STAT5 CUT&RUN signal centered on STAT5 peaks in vehicle– and FBP1i-treated Tregs. **(B)** Genome-browser tracks showing STAT5 and H3K27ac CUT&RUN signal across the LRRC32 locus (Ch11:76,580,000–76,701,262) in vehicle– and FBP1i-treated Tregs; the LRRC32 distal enhancer (dEnh) is indicated. **(C)** Metabolomic pathway analysis of FBP1i- versus vehicle-treated Tregs showing pathway impact score and statistical significance; Choline metabolism is highlighted. **(D)** Volcano plot of metabolite changes following FBP1i (paired two-tailed Student’s t-test, n = 4 donors). **(E)** Immunoblot analysis of global protein phosphocholination using the TEPC-15 antibody in vehicle– and FBP1i-treated Tregs in the presence or absence of the ChKα inhibitor RSM932A. **(F)** Endogenous STAT5A/B was immunoprecipitated from vehicle– and FBP1i-treated Tregs and analyzed by TEPC-15 immunoblotting to detect STAT5 phosphocholination; STAT5 phosphorylation (pSTAT5A/B, Tyr694/699) was assessed in parallel. **(G)** Relative LRRC32 expression in vehicle– and FBP1i-treated Tregs in the presence or absence of the ChKα inhibitor RSM932A (Welch’s t-test). **(H)** Total ChK enzymatic activity in vehicle– and FBP1i-treated Tregs over time (Welch’s t-tes**t). (I)** ChKα immunoprecipitation followed by immunoblotting for FBP1 and phosphotyrosine (pTyr) in vehicle– and FBP1i-treated Tregs. *P < 0.05, **P < 0.01, ***P < 0.001, ****P < 0.0001; ns, not significant.

Because STAT proteins can be regulated by metabolite-driven post-translational modifications (PTMs)^79^, we asked whether FBP1i alters the metabolic landscape of Tregs. Metabolomic profiling revealed separation between FBP1i– and vehicle-treated Tregs by sPLS-DA, while pathway analysis identified “choline metabolism” as the most perturbed network (**Figures 3C and S7E**). Consistent with this, paired analysis identified phosphocholine (PhCh), a key intermediate of the Kennedy pathway^80^, as the most strongly increased metabolite following FBP1i (P = 0.014) (**Figure 3D**). In contrast, betaine, a product of Ch oxidation that contributes to one-carbon metabolism, was modestly reduced (P = 0.057), whereas acetylcholine was not significantly altered (P = 0.32) (**Figure 3D**). Time-course ¹³C₃-Ch tracing further revealed progressively increased incorporation of labeled Ch into PhCh following FBP1i, consistent with enhanced flux through the Kennedy pathway (**Figure S7F**). We next asked whether the accumulation of Kennedy pathway metabolites contributes to impaired STAT5 activity and LRRC32 downregulation. Treatment of Tregs with either PhCh or its downstream metabolite CDP-Ch reduced LRRC32 expression (**Figure S7G**), phenocopying FBP1i and establishing a functional link between Kennedy pathway metabolite accumulation and LRRC32 downregulation.

Because PhCh can be covalently attached to proteins through phosphocholination^81^, we hypothesized that PhCh accumulation following FBP1i promotes STAT5 phosphocholination, thereby impairing its chromatin occupancy. Consistent with this hypothesis, immunoblotting with the PhCh-reactive antibody TEPC-15^81^ revealed markedly increased protein phosphocholination following FBP1i, which was abolished by treatment with the choline kinase alpha (ChKα) inhibitor RSM932A^82^, demonstrating its dependence on PhCh synthesis through the Kennedy pathway (**Figure 3E**). Furthermore, pre-incubation of TEPC-15 with excess free PhCh markedly reduced the immunoblotting signal, confirming antibody specificity (**Figure S7H**). Importantly, immunoprecipitation of endogenous STAT5 followed by TEPC-15 immunoblotting revealed increased PhCh-reactive signal following FBP1i, identifying STAT5 as a putative target of phosphocholination (**Figure 3F**). Notably, FBP1i did not alter STAT5 phosphorylation at Tyr694/699 (**Figure 3F**), indicating that this canonical PTM remained intact. Together, these findings support a model in which FBP1 restrains PhCh accumulation and STAT5 phosphocholination, thereby preserving STAT5 chromatin occupancy and LRRC32 transcription.

### FBP1 Restrains ChKα Activity to Limit PhCh Accumulation in Tregs

Having established that FBP1 inhibition drives PhCh accumulation, leading to impaired STAT5 binding at the LRRC32 dEnh, GARP downregulation, and FOXP3 loss, we next investigated the mechanism responsible for the increase in intracellular PhCh levels. Because PhCh is mainly generated from Ch through ChKα^83^, we tested whether this enzyme contributes to this process. Blocking ChKα, either with RSM932A^82^ or by CRISPR/Cas9-mediated knockout, significantly restored LRRC32 expression in FBP1i-treated Tregs (**Figures 3G, S7I and S7J**). To determine how FBP1 regulates ChKα-dependent PhCh production, we examined the expression of the Ch transporter SLC44A1 and ChKα, together with total ChK enzymatic activity. FBP1i did not alter SLC44A1 or ChKα expression but significantly increased total ChK activity (**Figures 3H and S7K**), suggesting that FBP1 regulates ChK activity through a post-transcriptional mechanism. Beyond its canonical metabolic role, FBP1 has been reported to exert non-canonical functions, including protein phosphatase activity^84^. Because ChKα activity is regulated by tyrosine phosphorylation^85^, we hypothesized that FBP1 may interact with ChKα to restrain its phosphorylation and enzymatic activity. Consistent with this model, FBP1 and ChKα co-immunoprecipitated in vehicle-treated Tregs, whereas this interaction was reduced following FBP1i (**Figure 3I**). Accordingly, FBP1i-treated cells showed increased ChKα tyrosine phosphorylation, consistent with enhanced ChKα activity (**Figure 3I**). Together, these findings suggest that FBP1 restrains ChKα phosphorylation and activity, thereby limiting PhCh production and metabolic flux through the Kennedy pathway in Tregs.

### The SL nTreg endotype exhibits FBP1-dependent lineage instability, is associated with increased DA, and is represented in LN kidneys

We next performed mechanistic validation studies in patient-derived SL nTregs to determine whether disruption of the FBP1/PhCh/GARP pathway directly contributes to FOXP3 downregulation during re-stimulation. Consistent with this model, CRISPR activation (CRISPRa)-mediated upregulation of FBP1 prevented FOXP3 loss in R-SL nTregs (**Figures 4A and S8A**). Moreover, recapitulating the phenotype induced by FBP1i, R-SL nTregs exhibited reduced GARP expression and SMAD2 phosphorylation, together with increased PhCh levels and protein phosphocholination (**Figures 4B, 4C, S8B, and S8C**). Importantly, both ChKα inhibition and exogenous TGF-β supplementation significantly restored FOXP3 expression in R-SL nTregs (**Figure 4D**). These findings validate dysregulation of the FBP1/PhCh/GARP signaling axis as a key mechanism driving FOXP3 instability in SL nTregs.

**Figure 4.**
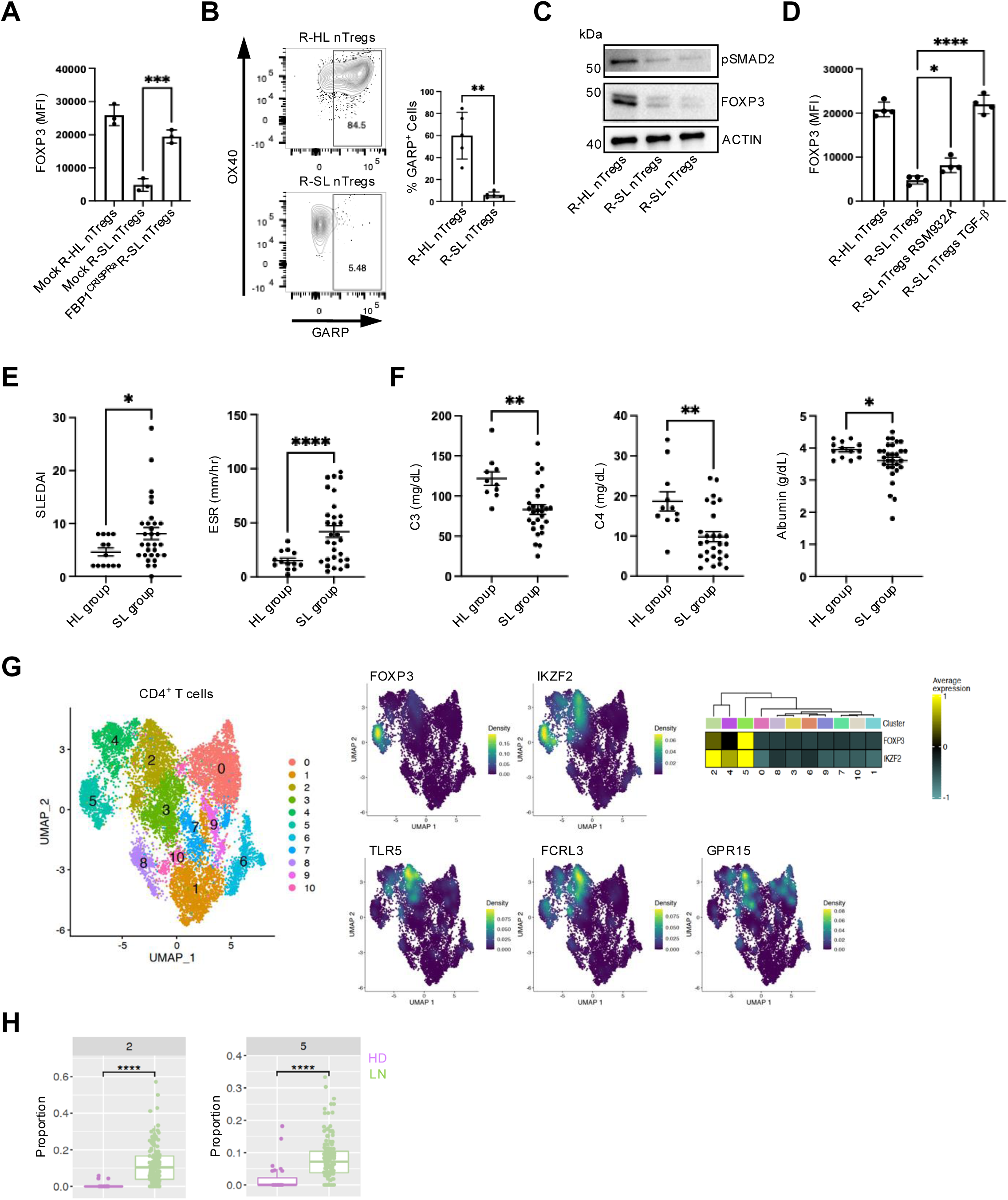
The SL nTreg endotype exhibits FBP1-dependent lineage instability, is associated with increased DA, and is represented in LN kidneys. **(A)** FOXP3 expression in R-HL and R-SL nTregs following CRISPRa-mediated FBP1 upregulation (Welch’s t-test). (B) Representative flow cytometry plots and quantification of GARP expression in R-HL and R-SL nTregs (Welch’s t-test). **(C)** Immunoblot analysis of phosphorylated SMAD2 (pSMAD2) and FOXP3 in R-HL and R-SL nTregs. **(D)** FOXP3 expression in R-HL and R-SL nTregs and in R-SL nTregs treated with a ChKα inhibitor or exogenous TGF-β (Welch’s t-test). **(E)** SLE Disease Activity Index (SLEDAI) and erythrocyte sedimentation rate (ESR) in patients classified as HL (n = 13) or SL (n = 30) (Mann–Whitney U test). **(F)** Serum complement C3 and C4 concentrations and albumin levels in HL and SL patients (Mann–Whitney U test). **(G)** Analysis of the Accelerating Medicines Partnership (AMP) lupus nephritis kidney scRNA-seq dataset^86^: UMAP of kidney CD4⁺ T cells resolved into eleven transcriptionally distinct subclusters, with expression of the Treg lineage factors FOXP3 and IKZF2 and of the SL nTreg-associated receptors TLR5, FCRL3, and GPR15 across subclusters. **(H)** Proportions of the SL-like naïve Treg subcluster (SC2) and the activated memory Treg subcluster (SC5) among kidney CD4⁺ T cells in HDs versus patients with LN (Mann–Whitney U test). *P < 0.05, **P < 0.01, ***P < 0.001, ****P < 0.0001; ns, not significant.

We next asked whether the SL nTreg state was associated with distinct clinical features. In a cross-sectional cohort of 43 pediatric patients, 13 were classified as HL and 30 as SL based on their blood nTreg endotype (**Table 1**). Patients with the SL endotype exhibited significantly greater DA than those with the HL endotype and increased systemic inflammation, as reflected by higher ESR (**Figure 4E**). SL patients also exhibited significantly lower complement C3 and C4 levels, hemoglobin and serum albumin concentrations, hematocrit, and red blood cell counts (**Figures 4F and S8D**). In contrast, the frequencies of anti-dsDNA, anti-Sm, anti-RNP, anti-SSA, anti-SSB, and antiphospholipid antibodies did not differ between endotypes, nor did exposure to hydroxychloroquine, corticosteroids, mycophenolate, or other medications (**Figure S8E**).

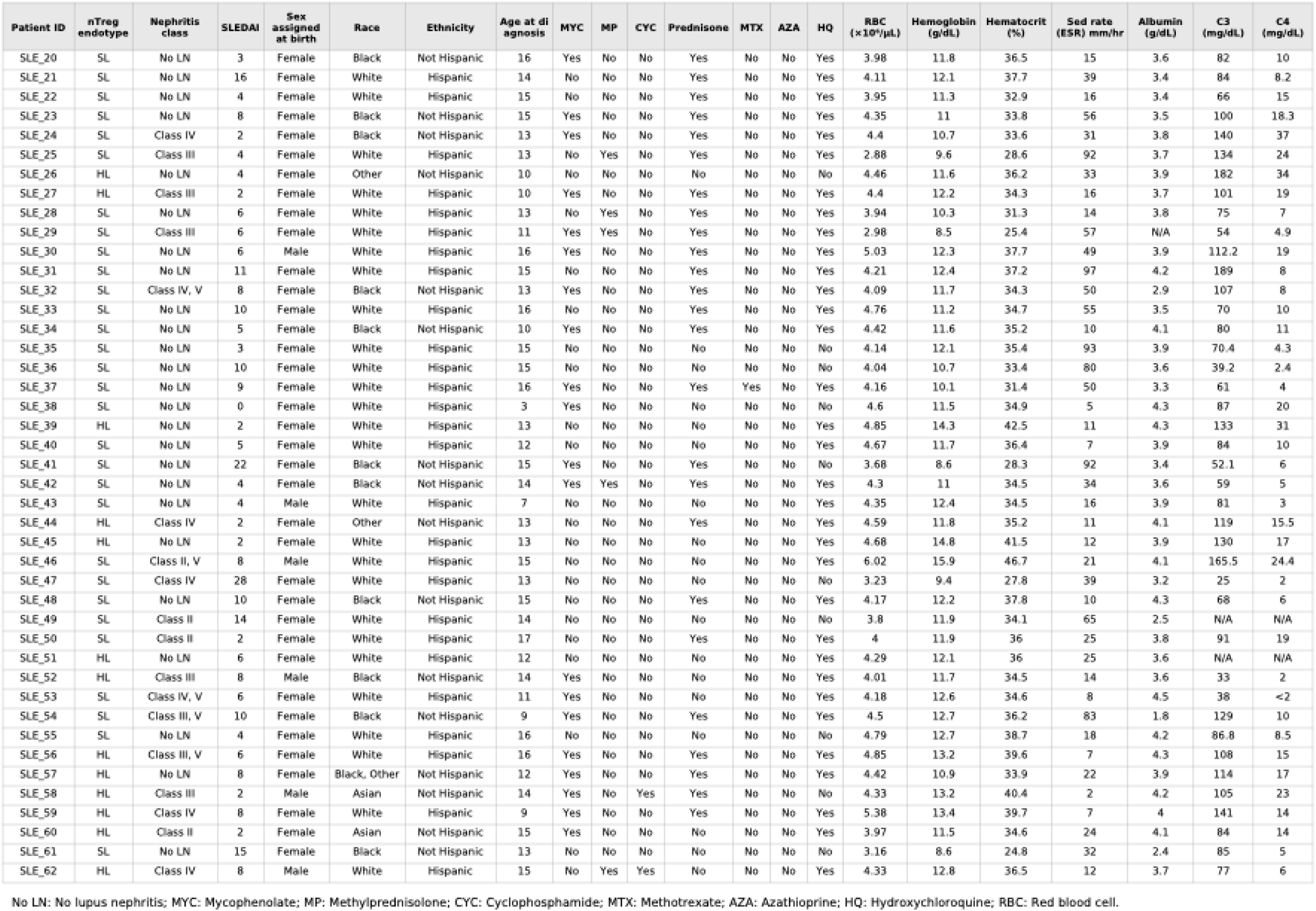
Table 1.

| **Patient ID** | **nTreg endotype** | **Nephritis class** | **SLEDAI** | **Sex assigned at birth** | **Race** | **Ethnicity** | **Age at diagnosis** | **MYC** | **MP** | **CYC** | **Prednisone** | **MTX** | **AZA** | **HQ** | **RBC (×10<sup>6</sup>/µL)** | **Hemoglobin (g/dL)** | **Hematocrit (%)** | **Sed rate (ESR) mm/hr** | **Albumin (g/dL)** | **C3 (mg/dL)** | **C4 (mg/dL)** |
|---|---|---|---|---|---|---|---|---|---|---|---|---|---|---|---|---|---|---|---|---|---|
| SLE_20 | SL | No LN | 3 | Female | Black | Not Hispanic | 16 | Yes | No | No | Yes | No | No | Yes | 3.98 | 11.8 | 36.5 | 15 | 3.6 | 82 | 10 |
| SLE_21 | SL | No LN | 16 | Female | White | Hispanic | 14 | No | No | No | Yes | No | No | Yes | 4.11 | 12.1 | 37.7 | 39 | 3.4 | 84 | 8.2 |
| SLE_22 | SL | No LN | 4 | Female | White | Hispanic | 15 | No | No | No | Yes | No | No | Yes | 3.95 | 11.3 | 32.9 | 16 | 3.4 | 66 | 15 |
| SLE_23 | SL | No LN | 8 | Female | Black | Not Hispanic | 15 | Yes | No | No | Yes | No | No | Yes | 4.35 | 11 | 33.8 | 56 | 3.5 | 100 | 18.3 |
| SLE_24 | SL | Class IV | 2 | Female | Black | Not Hispanic | 13 | Yes | No | No | Yes | No | No | Yes | 4.4 | 10.7 | 33.6 | 31 | 3.8 | 140 | 37 |
| SLE_25 | SL | Class III | 4 | Female | White | Hispanic | 13 | No | Yes | No | Yes | No | No | Yes | 2.88 | 9.6 | 28.6 | 92 | 3.7 | 134 | 24 |
| SLE_26 | HL | No LN | 4 | Female | Other | Not Hispanic | 10 | No | No | No | No | No | No | No | 4.46 | 11.6 | 36.2 | 33 | 3.9 | 182 | 34 |
| SLE_27 | HL | Class III | 2 | Female | White | Hispanic | 10 | Yes | No | No | Yes | No | No | Yes | 4.4 | 12.2 | 34.3 | 16 | 3.7 | 101 | 19 |
| SLE_28 | SL | No LN | 6 | Female | White | Hispanic | 13 | No | Yes | No | Yes | No | No | Yes | 3.94 | 10.3 | 31.3 | 14 | 3.8 | 75 | 7 |
| SLE_29 | SL | Class III | 6 | Female | White | Hispanic | 11 | Yes | Yes | No | Yes | No | No | Yes | 2.98 | 8.5 | 25.4 | 57 | N/A | 54 | 4.9 |
| SLE_30 | SL | No LN | 6 | Male | White | Hispanic | 16 | Yes | No | No | Yes | No | No | Yes | 5.03 | 12.3 | 37.7 | 49 | 3.9 | 112.2 | 19 |
| SLE_31 | SL | No LN | 11 | Female | White | Hispanic | 15 | No | No | No | Yes | No | No | Yes | 4.21 | 12.4 | 37.2 | 97 | 4.2 | 189 | 8 |
| SLE_32 | SL | Class IV, V | 8 | Female | Black | Not Hispanic | 13 | Yes | No | No | Yes | No | No | Yes | 4.09 | 11.7 | 34.3 | 50 | 2.9 | 107 | 8 |
| SLE_33 | SL | No LN | 10 | Female | White | Hispanic | 16 | No | No | No | Yes | No | No | Yes | 4.76 | 11.2 | 34.7 | 55 | 3.5 | 70 | 10 |
| SLE_34 | SL | No LN | 5 | Female | Black | Not Hispanic | 10 | Yes | No | No | Yes | No | No | Yes | 4.42 | 11.6 | 35.2 | 10 | 4.1 | 80 | 11 |
| SLE_35 | SL | No LN | 3 | Female | White | Hispanic | 15 | No | No | No | No | No | No | No | 4.14 | 12.1 | 35.4 | 93 | 3.9 | 70.4 | 4.3 |
| SLE_36 | SL | No LN | 10 | Female | White | Hispanic | 15 | No | No | No | No | No | No | No | 4.04 | 10.7 | 33.4 | 80 | 3.6 | 39.2 | 2.4 |
| SLE_37 | SL | No LN | 9 | Female | White | Hispanic | 16 | Yes | No | No | Yes | Yes | No | Yes | 4.16 | 10.1 | 31.4 | 50 | 3.3 | 61 | 4 |
| SLE_38 | SL | No LN | 0 | Female | White | Hispanic | 3 | Yes | No | No | No | No | No | No | 4.6 | 11.5 | 34.9 | 5 | 4.3 | 87 | 20 |
| SLE_39 | HL | No LN | 2 | Female | White | Hispanic | 13 | No | No | No | No | No | No | Yes | 4.85 | 14.3 | 42.5 | 11 | 4.3 | 133 | 31 |
| SLE_40 | SL | No LN | 5 | Female | White | Hispanic | 12 | No | No | No | No | No | No | Yes | 4.67 | 11.7 | 36.4 | 7 | 3.9 | 84 | 10 |
| SLE_41 | SL | No LN | 22 | Female | Black | Not Hispanic | 15 | Yes | No | No | Yes | No | No | No | 3.68 | 8.6 | 28.3 | 92 | 3.4 | 52.1 | 6 |
| SLE_42 | SL | No LN | 4 | Female | Black | Not Hispanic | 14 | Yes | Yes | No | Yes | No | No | Yes | 4.3 | 11 | 34.5 | 34 | 3.6 | 59 | 5 |
| SLE_43 | SL | No LN | 4 | Male | White | Hispanic | 7 | No | No | No | No | No | No | Yes | 4.35 | 12.4 | 34.5 | 16 | 3.9 | 81 | 3 |
| SLE_44 | HL | Class IV | 2 | Female | Other | Not Hispanic | 13 | No | No | No | Yes | No | No | Yes | 4.59 | 11.8 | 35.2 | 11 | 4.1 | 119 | 15.5 |
| SLE_45 | HL | No LN | 2 | Female | White | Hispanic | 13 | No | No | No | No | No | No | Yes | 4.68 | 14.8 | 41.5 | 12 | 3.9 | 130 | 17 |
| SLE_46 | SL | Class II, V | 8 | Male | White | Hispanic | 15 | No | No | No | No | No | No | Yes | 6.02 | 15.9 | 46.7 | 21 | 4.1 | 165.5 | 24.4 |
| SLE_47 | SL | Class IV | 28 | Female | White | Hispanic | 13 | No | No | No | No | No | No | No | 3.23 | 9.4 | 27.8 | 39 | 3.2 | 25 | 2 |
| SLE_48 | SL | No LN | 10 | Female | Black | Not Hispanic | 15 | No | No | No | Yes | No | No | Yes | 4.17 | 12.2 | 37.8 | 10 | 4.3 | 68 | 6 |
| SLE_49 | SL | Class II | 14 | Female | White | Hispanic | 14 | No | No | No | No | No | No | No | 3.8 | 11.9 | 34.1 | 65 | 2.5 | N/A | N/A |
| SLE_50 | SL | Class II | 2 | Female | White | Hispanic | 17 | No | No | No | Yes | No | No | Yes | 4 | 11.9 | 36 | 25 | 3.8 | 91 | 19 |
| SLE_51 | HL | No LN | 6 | Female | White | Hispanic | 12 | No | No | No | No | No | No | Yes | 4.29 | 12.1 | 36 | 25 | 3.6 | N/A | N/A |
| SLE_52 | HL | Class III | 8 | Male | Black | Not Hispanic | 14 | Yes | No | No | No | No | No | Yes | 4.01 | 11.7 | 34.5 | 14 | 3.6 | 33 | 2 |
| SLE_53 | SL | Class IV, V | 6 | Female | White | Hispanic | 11 | Yes | No | No | No | No | No | Yes | 4.18 | 12.6 | 34.6 | 8 | 4.5 | 38 | <2 |
| SLE_54 | SL | Class III, V | 10 | Female | Black | Not Hispanic | 9 | Yes | No | No | Yes | No | No | Yes | 4.5 | 12.7 | 36.2 | 83 | 1.8 | 129 | 10 |
| SLE_55 | SL | No LN | 4 | Female | White | Hispanic | 16 | No | No | No | No | No | No | No | 4.79 | 12.7 | 38.7 | 18 | 4.2 | 86.8 | 8.5 |
| SLE_56 | HL | Class III, V | 6 | Female | White | Hispanic | 16 | Yes | No | No | Yes | No | No | Yes | 4.85 | 13.2 | 39.6 | 7 | 4.3 | 108 | 15 |
| SLE_57 | HL | No LN | 8 | Female | Black, Other | Not Hispanic | 12 | Yes | No | No | Yes | No | No | Yes | 4.42 | 10.9 | 33.9 | 22 | 3.9 | 114 | 17 |
| SLE_58 | HL | Class III | 2 | Male | Asian | Not Hispanic | 14 | Yes | No | Yes | Yes | No | No | No | 4.33 | 13.2 | 40.4 | 2 | 4.2 | 105 | 23 |
| SLE_59 | HL | Class IV | 8 | Female | White | Hispanic | 9 | Yes | No | No | Yes | No | No | Yes | 5.38 | 13.4 | 39.7 | 7 | 4 | 141 | 14 |
| SLE_60 | HL | Class II | 2 | Female | Asian | Not Hispanic | 15 | Yes | No | No | No | No | No | Yes | 3.97 | 11.5 | 34.6 | 24 | 4.1 | 84 | 14 |
| SLE_61 | SL | No LN | 15 | Female | Black | Not Hispanic | 13 | No | No | No | No | No | No | No | 3.16 | 8.6 | 24.8 | 32 | 2.4 | 85 | 5 |
| SLE_62 | HL | Class IV | 8 | Male | White | Hispanic | 15 | No | Yes | Yes | No | No | No | Yes | 4.33 | 12.8 | 36.5 | 12 | 3.7 | 77 | 6 |

No LN: No lupus nephritis; MYC: Mycophenolate; MP: Methylprednisolone; CYC: Cyclophosphamide; MTX: Methotrexate; AZA: Azathioprine; HQ: Hydroxychloroquine; RBC: Red blood cell.

Finally, to determine whether the SL nTreg program is represented within the inflamed tissue, we reanalyzed the scRNA-seq dataset generated by the Accelerating Medicines Partnership (AMP) consortium, comprising kidney biopsies from patients with LN and HDs^86^. NK/T cells were extracted and re-clustered to resolve CD4⁺ T cell heterogeneity, yielding eleven transcriptionally distinct CD4⁺ T cell SCs (**Figure 4G**). Two SCs co-expressed the canonical Treg lineage factors FOXP3 and IKZF2, with SC5 displaying an activated memory Treg phenotype characterized by high FOXP3, CTLA4, IL2RA, TNFRSF9, TNFRSF18, LAYN, and HLA-DRB1 expression, but lacking detectable TLR5 (**Figures 4G and S9A**). In contrast, SC2 exhibited a naïve-like transcriptional program marked by SELL, LEF1, MAL, CCR7, KLF2, and TCF7 and expressed lower levels of FOXP3 (**Figures 4G and S9A**). Notably, this latter SC recapitulated the phenotype of blood SL nTregs, expressing FCRL3, TLR5, and GPR15 (**Figure 4G**). Consistent with our observations in blood^26^, both Treg populations were significantly expanded in LN compared with HD kidneys (SC2: median 10.5% versus 0% of kidney CD4⁺ T cells, P = 9.1 × 10⁻¹¹; SC5: median 7.1% versus 0%, P = 1.5 × 10⁻⁷), and were detectable in the vast majority of LN samples (SC2: 123/150; SC5: 126/150) but only rarely in HDs (3/27 and 7/27, respectively) (**Figure 4H**). Together, these findings establish the SL nTreg endotype as a clinically relevant state associated with increased DA and demonstrate that its characteristic mucosal program is also present in Tregs within LN kidneys.

### TLR5–HDAC9 signaling represses FBP1 expression and is counteracted by Hedgehog signaling

Having established FBP1 downregulation as a driver of SL nTreg instability, we next sought to identify upstream pathways regulating FBP1 expression using the expanded HD nTreg model described above. Given the prominent type I IFN signature observed in SLE patients^2,87,88^ and the elevated expression of ISGs in SL relative to HL nTregs (**Figure S10A**), we first investigated whether enhanced IFN signaling contributed to the emergence of the FBP1^low^ state. However, treatment of Tregs with type I IFNs failed to reduce FBP1 expression ( **Figure S10B**), indicating that FBP1 downregulation is unlikely to be driven directly by enhanced IFN signaling.

Among the transcriptional features distinguishing HL from SL nTregs, we observed increased expression of TLR5, which was confirmed at the protein level by flow cytometry, with TLR5 surface expression positively correlating with SLEDAI scores (**Figures 5A, S1D and S10C**). We previously showed that engagement of TLR5 by Flg impairs the suppressive function of SLE nTregs^26^. We therefore hypothesized that activation of the TLR5/Flg axis contributes to the emergence of the FBP1^low^ state. Because, similarly to memory Tregs, expanded HD nTregs lose TLR5 expression, we first used CRISPRa to upregulate TLR5 expression to levels comparable to those observed in SL nTregs and then stimulated the cells with Flg ( **Figure S10D**). Flg induced IKKα/β phosphorylation and IκBα degradation exclusively in TLR5-overexpressing Tregs (TLR5^CRISPRa^ Tregs), confirming activation of the NF-κB pathway (**Figure 5B**). TLR5 activation rapidly reduced FBP1 expression by 18 h without affecting LRRC32 or FOXP3 expression at any time point examined, indicating that TLR5 signaling alone is insufficient to destabilize Treg lineage identity (**Figure 5C**). Because SL nTregs lose FOXP3 only after TCR-mediated differentiation into mTregs (**Figure 1B**), we next asked whether TCR signaling cooperates with TLR5 activation. Indeed, combined TCR and Flg stimulation induced a sequential loss of Treg-associated molecules, with FBP1 and LRRC32 declining by 18 h, followed by FOXP3 downregulation beginning at 36 h and reaching maximal downregulation by 54 h (**Figure 5D**). SL nTregs also upregulated FCRL3, a receptor for secretory IgA (sIgA)^44^ (**Figures S1D and S10C**). However, stimulation of FCRL3^CRISPRa^ Tregs with sIgA did not affect FBP1 expression (**Figures S10E and S10F**), suggesting that FBP1 downregulation is not a general consequence of mucosal-associated receptor engagement. Together, these findings identify TLR5 signaling as a selective upstream regulator of FBP1 expression and support a two-step model in which TLR5 activation establishes a primed FBP1^low^ state that sensitizes nTregs to subsequent TCR-dependent loss of GARP and FOXP3.

**Figure 5.**
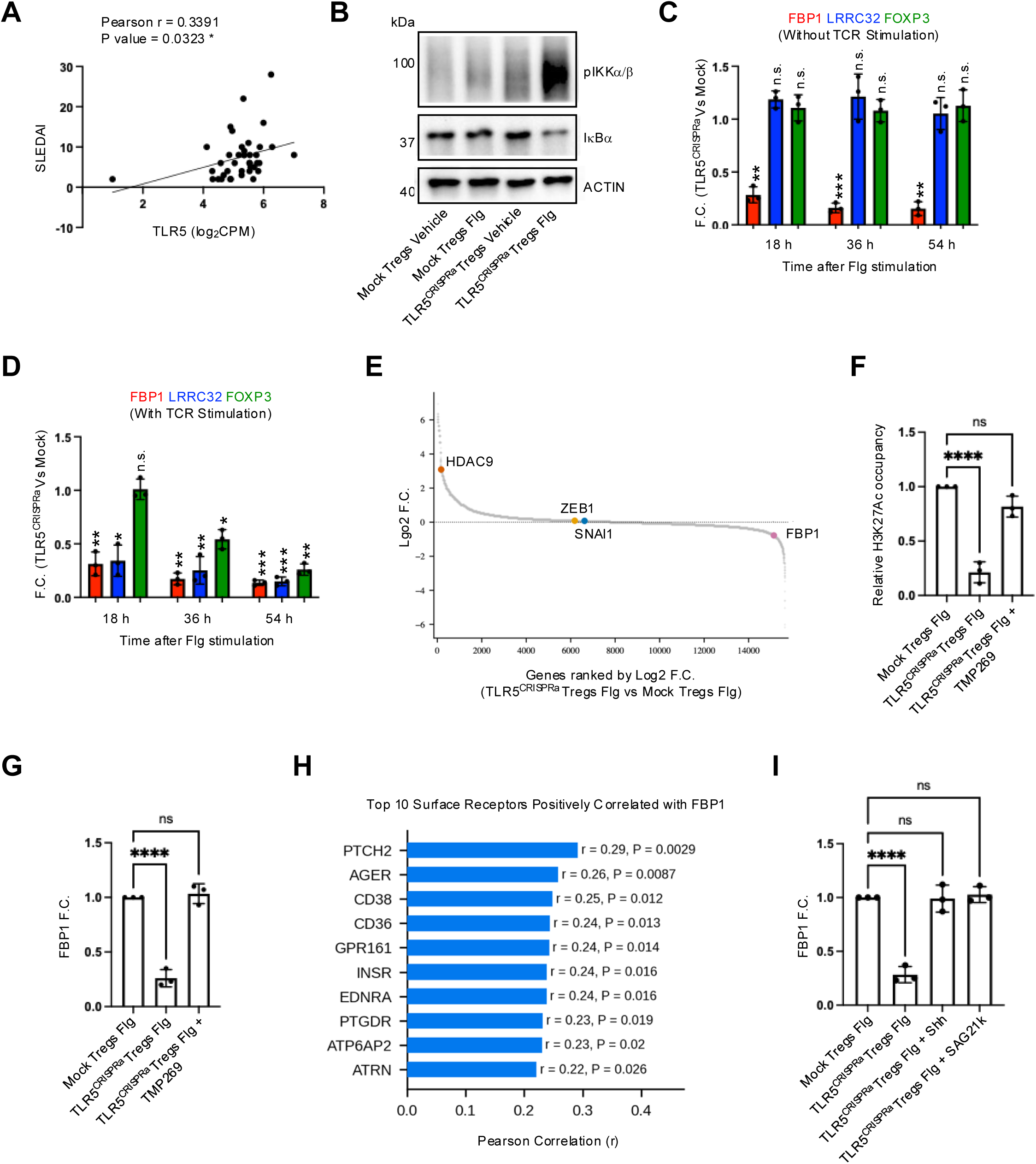
TLR5 signaling induces class IIa HDAC-dependent FBP1 repression, which is counteracted by Hedgehog (Hh) signaling. **(A)** Correlation between TLR5 expression in circulating nTregs and SLEDAI in patients with SLE. **(B)** Immunoblot analysis of phosphorylated IKKα/β (pIKKα/β) and IκBα following flagellin (Flg) stimulation of mock or TLR5^CRISPRa^ Tregs. Time-course analysis of FBP1, LRRC32, and FOXP3 expression in mock and TLR5^CRISPRa^ Tregs following Flg stimulation in the absence **(C)** or presence **(D)** of TCR stimulation, expressed as fold change relative to mock controls (Welch’s t-test). **(E)** Ranked differential gene expression plot comparing Flg-stimulated TLR5^CRISPRa^ and mock-control Tregs, with selected genes highlighted. **(F)** CUT&RUN-qPCR analysis of H3K27ac enrichment at the FBP1 first-intron enhancer in Flg-stimulated TLR5^CRISPRa^ Tregs cultured in the presence or absence of the class IIa HDAC inhibitor TMP269 (one-way ANOVA). **(G)** Relative FBP1 expression in Flg-stimulated TLR5^CRISPRa^ Tregs cultured in the presence or absence of TMP269 (one-way ANOVA). **(H)** Pearson correlation of FBP1 expression with genes encoding surface receptors across SLE nTregs. The top 10 positively correlated receptors are shown. **(I)** Relative FBP1 expression in Flg-stimulated TLR5^CRISPRa^ Tregs cultured in the presence or absence of Sonic Hedgehog (Shh) or the Smoothened agonist SAG21k (one-way ANOVA). *P < 0.05, **P < 0.01, ***P < 0.001, ****P < 0.0001; ns, not significant.

To investigate the mechanism by which TLR5 ligation downregulates FBP1, we performed RNA-seq on mock-transfected and TLR5^CRISPRa^ Tregs + Flg. As expected, FBP1 expression was reduced in TLR5^CRISPRa^ Tregs following Flg stimulation (**Figure 5E**), while GSEA of the log₂ fold change–ranked transcriptome confirmed activation of NF-κB signaling (**Figure S10G**). Notably, the previously described transcriptional repressors of FBP1, ZEB1 and SNAI1^31^, were not induced (**Figure 5E**), suggesting that TLR5-mediated FBP1 downregulation occurs through an alternative regulatory mechanism. Among the genes induced in TLR5^CRISPRa^ Tregs + Flg, the class IIa histone deacetylase HDAC9 emerged as one of the most strongly upregulated transcripts (**Figure 5E**), a finding validated by immunoblotting (**Figure S10H**). HDAC9 has been implicated in the negative regulation of Treg function^49,89^, while HDAC-mediated H3K27 deacetylation at a defined first-intron enhancer represses FBP1 transcription in hepatocellular carcinoma^90^. Notably, HDAC9 was significantly upregulated in circulating SL compared with HL nTregs (**Figure S1D**), and its expression across all SLE nTregs correlated inversely with FBP1 and positively with TLR5 (**Figure S10I**), suggesting a potential role for HDAC9 in TLR5-mediated FBP1 repression. We therefore hypothesized that TLR5 ligation induces HDAC9, which is recruited to the FBP1 enhancer to promote local H3K27 deacetylation and transcriptional repression. Consistent with this model, CUT&RUN-qPCR for H3K27ac revealed reduced acetylation at the FBP1 first-intron enhancer in TLR5^CRISPRa^ Tregs + Flg, an effect prevented by the class IIa HDAC inhibitor TMP269^91^ (**Figure 5F**). Moreover, TMP269 rescued FBP1 expression in TLR5^CRISPRa^ Tregs + Flg (**Figure 5G**). Together, these data support a TLR5–HDAC9 axis that represses FBP1 in Tregs through enhancer H3K27 deacetylation.

We finally sought to identify therapeutically targetable pathways capable of counteracting TLR5-mediated FBP1 downregulation. To this end, we performed a correlation analysis of FBP1 expression across blood SLE nTregs and prioritized positively correlated genes encoding surface receptors. PTCH2, a receptor and transcriptional target of Hh signaling^92^, emerged among the highest-ranking candidates (r = 0.29, P = 0.0029) (**Figure 5H**), suggesting that Hh pathway activity might counteract the emergence of the FBP1^low^ state. Consistently, Sonic Hedgehog (Shh) or the Smoothened agonist SAG21k activated Hh signaling in Tregs, as evidenced by induction of the canonical target genes GLI1 and PTCH1^92^, and preserved FBP1 expression in TLR5^CRISPRa^ Tregs + Flg (**Figures 5I and S10J)**, indicating that TLR5 signaling destabilizes human Tregs by repressing FBP1, whereas Hh signaling counteracts this effect and helps maintain Treg stability.

## DISCUSSION

The mechanisms governing human Treg lineage stability and how their disruption contributes to autoimmunity remain incompletely understood. Here, using SLE as a human disease framework, we demonstrate that Treg dysfunction extends beyond numerical or suppressive deficiencies to encompass activation-induced loss of lineage identity, defining a molecular endotype associated with DA. Mechanistically, we identify an unexpected role for the gluconeogenic enzyme FBP1 in safeguarding Treg identity by restraining Ch metabolism and preventing STAT5 phosphocholination, thereby preserving the GARP–TGF-β–FOXP3 regulatory circuit. We further demonstrate that bacterial Flg sensing through TLR5 compromises Treg lineage stability by disrupting this metabolic regulatory axis. Collectively, our findings establish a new conceptual framework in which microbial cues and metabolic pathways converge to regulate transcription factor activity through an unconventional PTM, providing insights into the mechanisms governing human Treg lineage stability and the breakdown of immune tolerance in autoimmunity.

FBP1 is a rate-limiting enzyme of gluconeogenesis that hydrolyzes fructose-1,6-bisphosphate to fructose-6-phosphate, and inherited FBP1 deficiency causes fasting hypoglycemia and lactic acidosis^93^. Beyond its canonical gluconeogenic role, however, FBP1 also regulates transcriptional programs and protein dephosphorylation through non-canonical mechanisms^31^, and its loss promotes tumorigenesis by enhancing glycolytic metabolism^59^. However, the role of FBP1 in regulating Treg lineage stability and function has remained unexplored. Here, we show that FBP1 maintains Treg stability and FOXP3 expression, and that this function is independent of glycolysis: although FBP1 inhibition increased glycolytic flux, pharmacologic blockade of glycolysis failed to restore FOXP3 in FBP1i-treated Tregs. This finding contrasts with the established paradigm in which excessive glycolysis driven by the mTOR–c-MYC axis impairs Treg stability and promotes FOXP3 loss^63–65,94^. This discrepancy may reflect the ability of mTOR and c-MYC to coordinate broader anabolic and transcriptional programs beyond glycolysis, whereas FBP1 inhibition may increase glycolytic flux without engaging these programs. Consistent with this, glycolysis is not uniformly detrimental to Tregs as it supports activation^95^, migration^96^, and expression of functional human FOXP3 splice variants^97^. Thus, the impact of enhanced glycolysis on Treg stability may depend on its upstream drivers, magnitude, duration, and integration with lineage-defining signaling pathways rather than on glycolytic flux per se. In this context, increased glycolysis in FBP1i-treated Tregs appears to represent a parallel metabolic consequence of FBP1 loss rather than a causal mediator of lineage instability.

Metabolic intermediates may function not only as substrates for bioenergetic pathways, but also as direct regulators of gene transcription through PTMs. Thus, acetyl-CoA, succinyl-CoA, and lactate mediate histone modifications that link cellular metabolism to chromatin remodeling and gene expression^98^. More recently, pyruvate has been shown to directly modify STAT1, demonstrating that metabolic intermediates can regulate transcription factor activity^79^. Our findings extend this emerging concept by identifying phosphocholination as a previously unrecognized PTM linking Ch metabolism to STAT5-mediated transcriptional regulation. Prior studies have largely focused on phosphocholination in the context of bacterial pathogenesis, where the Legionella pneumophila effector AnkX transfers PhCh to host Rab GTPases, thereby disrupting vesicular trafficking during infection^81^. This modification is reversible through the bacterial dephosphocholinase Lem3, demonstrating that phosphocholination can be enzymatically regulated through dedicated writer and eraser activities^99^. However, the enzymatic machinery underlying protein phosphocholination in mammalian cells remains unknown, and whether these cells possess dedicated PhCh transferases and dephosphocholinases analogous to those of the bacterial AnkX–Lem3 system remains to be determined. Defining these enzymes and their substrates may reveal a previously unrecognized mechanism through which cellular metabolism regulates immune-cell signaling and function.

Growing evidence implicates gut dysbiosis in SLE pathogenesis, with alterations in gut microbial composition associated with DA in both adult and pediatric patients^100,101^. Microbial orthologs of lupus-associated autoantigens can trigger autoreactive immune responses^102^, while translocation of intestinal pathobionts has been linked to systemic immune activation^103^. We previously showed that circulating lupus nTregs express high levels of TLR5 and exhibit impaired suppressive function following acute Flg stimulation^26^. Here, we establish elevated TLR5 expression as a defining feature of SL nTregs and extend our previous findings by identifying a mechanism through which TLR5 signaling compromises Treg lineage stability. Specifically, Flg exposure induces an FBP1^low^ primed state that predisposes nTregs to FOXP3 loss upon TCR activation and differentiation into mTregs. These findings link microbial sensing in nTregs to metabolic reprogramming and subsequent lineage instability, providing a potential mechanistic explanation for the impaired suppressive function previously observed following Flg exposure. Interestingly, whereas direct FBP1 inhibition downregulated GARP, TLR5 ligation reduced FBP1 without affecting GARP expression, which was lost only upon subsequent TCR stimulation. This closely mirrors the phenotype of SL nTregs, which retain GARP expression at baseline despite reduced FBP1 levels but lose it upon activation. One possible explanation is that TLR5 simultaneously activates compensatory signaling pathways that preserve GARP expression. Indeed, TLR5 activates NF-κB^104^, a direct transcriptional regulator of LRRC32^74^, which may counteract the effects of FBP1 downregulation on GARP expression. Where SL nTregs encounter Flg remains an open question. Exposure to microbial TLR5 ligands may occur in the circulation following their translocation across a compromised intestinal barrier^105,106^ or locally within the intestinal mucosa, potentially facilitated by GPR15-mediated homing of SL nTregs to this tissue^41–43^.

Identifying targetable surface pathways that preserve Treg stability is important for developing therapeutic strategies in autoimmune diseases, as illustrated by the reversal of GC-induced impairment of human Treg function through TNFR2 co-stimulation^46^. Here, we show that activation of Hh signaling counterbalances the TLR5–FBP1 axis and helps preserve Treg stability. These findings are consistent with a recent study showing that Hh signaling supports Treg differentiation and suppressive activity, whereas Hh inhibition promotes loss of FOXP3 through altered O-GlcNAcylation of FOXP3 and STAT3^107^. Future studies should determine whether Hh signaling acts directly at the FBP1 locus, suppresses TLR5/NF-κB signaling, or preserves Treg stability through O-GlcNAcylation.

Establishing whether nTreg endotypes reflect clinically meaningful differences in DA is essential for determining their potential utility in patient stratification and disease monitoring. Consistent with this possibility, the SL nTreg endotype was associated with higher DA, systemic inflammation, and hypocomplementemia. However, because these associations were established in a cross-sectional cohort, our data cannot distinguish whether the HL and SL endotypes represent stable patient characteristics or dynamic immune states that change with DA. Resolving this question and determining whether transitions between endotypes precede or accompany changes in DA, treatment response, and/or the development of organ involvement represents an important direction for future longitudinal studies. Extending these findings to the target organ through reanalysis of the AMP consortium kidney scRNA-seq dataset^86^ identified an nTreg population that recapitulated the defining mucosal program of blood SL nTregs and was markedly expanded in LN kidneys. These findings suggest that the SL nTreg endotype may define a clinically relevant immune state that links blood and target organ nTreg dysfunction and has biomarker implications.

We show that SL nTregs acquire a Th2-like/cytotoxic Ex-Treg phenotype upon TCR-driven differentiation in vitro. A role for Th2-type immunity in SLE is well documented, as IgE autoantibodies associate with DA, renal inflammation, and nephritis relapse^108–110^, and IgE-activated basophils promote Th2 differentiation and autoantibody production^111,112^. Furthermore, human Ex-Tregs have previously been shown to acquire cytotoxic features^113^. However, the combined Th2-like/cytotoxic Ex-Treg phenotype observed in vitro was not readily identifiable in the blood or kidneys of our SLE patients, raising the possibility that local tissue-derived signals in vivo may redirect destabilized nTregs toward alternative effector fates^20,21^. Interestingly, in LN kidneys, we identified a subcluster (SC4) neighboring SL nTregs expressing IKZF2, TIGIT, and CTLA4 together with Tph-like features, including high expression of CXCL13 and PD-1^114^, while lacking detectable FOXP3. Future studies will help establish the developmental relationship between these populations and elucidate how tissue-derived signals shape the effector fate of destabilized SL nTregs in vivo.

## ACKNOWLEDGEMENTS

We thank all patients and their families who participated in this study, as well as the clinical staff of the Pediatric Rheumatology Clinics at Scottish Rite for Children and Children’s Medical Center Dallas, particularly Simrat Morris, MD; Kendra Lauer, DO; Esraa Eloseily, MD; and Kristina Ciaglia, MD, for their assistance with patient recruitment and sample collection. We thank Thomas Miller for assistance with fluorescence-activated cell sorting and acknowledge the support of the Epigenomics, Metabolomics, and Proteomics Cores at Weill Cornell Medicine. We thank Arnon Arazi, PhD, and Anne Davidson, MD (Feinstein Institutes for Medical Research, Manhasset, NY), as well as members of the Accelerating Medicines Partnership (AMP) consortium, for providing the processed T/NK cell scRNA-seq dataset from kidney tissues. We also thank Marietta S. Kaspers, PhD (University Medical Center Hamburg-Eppendorf, Hamburg, Germany), for helpful discussions on protein phosphocholination. This work was supported by the National Institutes of Health (NIH) through grants U19AI144301-06 (NIAID/Autoimmunity Centers of Excellence; to V.P. and S.C.), P50AR070594-06 (NIAMS/Center for Lupus Research; to V.P.), and R56AI195877-01A1 (NIAID; to S.C.), as well as by funding from the Drukier Institute for Children’s Health at Weill Cornell Medicine.

## DECLARATION OF GENERATIVE AI AND AI-ASSISTED TECHNOLOGIES IN THE WRITING PROCESS

During the preparation of this manuscript, the authors used ChatGPT (OpenAI) to assist with language editing, improving clarity, and refining the presentation of the text. The authors reviewed and edited all AI-assisted content and take full responsibility for the final manuscript.

## METHODS

### Human subjects

Children and adolescents with SLE and matched healthy donors (HDs) were enrolled through the pediatric rheumatology clinics at Texas Scottish Rite Hospital for Children and Children’s Medical Center in Dallas, Texas. All study procedures were conducted in accordance with protocols approved by the Institutional Review Boards (IRBs) at Weill Cornell Medicine (IRB nos. 22-03024618, 22-07025013, 17-11018757, and 0604008488-07), the University of Texas Southwestern Medical Center (IRB no. STU 092010-167), and the Hospital for Special Surgery (IRB no. 2019-2338). Informed consent and/or assent was obtained, as appropriate, for participants aged 0–25 years. All participants provided authorization for coded information derived from their samples to be shared with external entities through publications and/or other data-sharing mechanisms. Blood samples were collected in acid citrate dextrose (ACD) tubes (BD Biosciences), and clinical and laboratory parameters were recorded. Clinical DA was assessed using the SLEDAI-2K^115^.

### Flow cytometric sorting

Peripheral blood mononuclear cells (PBMCs) were isolated from whole blood by Ficoll-Paque density-gradient centrifugation. CD4⁺ T cells were subsequently enriched using the EasySep Human CD4⁺ T Cell Isolation Kit (STEMCELL Technologies). Naïve regulatory T cells (nTregs) were purified from the enriched CD4⁺ T-cell fraction by fluorescence-activated cell sorting (FACS) as viable (7-AAD⁻) CD3⁺ CD4⁺ CD25⁺ CD127^low^ CD45RA⁺ cells, following the human nTreg gating strategy described by Miyara et al^36^. Cells were stained with antibodies against CD3 (PE, clone UCHT1), CD4 (BV510, clone OKT4), CD25 (APC, clone BC96), CD127 (BV421, clone A019D5), and CD45RA (BV785, clone HI100), all from BioLegend, and sorted using an Aurora CS spectral cell sorter (Cytek Biosciences). Sorted nTreg purity routinely exceeded 99.9%. Comparable demethylation of the FOXP3 Treg-specific demethylated region (TSDR) across healthy donors (HD) and patients with healthy-like (HL) and SLE-like (SL) nTreg endotypes further supported the equivalent lineage identity of the sorted populations.

### Cell culture

Sorted HD, HL, and SL nTregs were activated with anti-CD3/CD28-coated Dynabeads (Dynabeads Human T-Activator CD3/CD28, Thermo Fisher Scientific) at a bead-to-cell ratio of 8:1 (20 µL of bead suspension, 4 × 10⁷ beads/mL, per 1 × 10⁵ cells) in the presence of recombinant human IL-2 (200 ng/mL; BioLegend) in TexMACS medium (Miltenyi Biotec) supplemented with 5% human AB serum (Sigma-Aldrich). After 7 days, Dynabeads were removed, and cells were maintained in IL-2 (100 ng/mL; BioLegend) without further TCR stimulation until day 13. Cells were then restimulated with Dynabeads at a bead-to-cell ratio of 4:1 (10 µL of bead suspension, 4 × 10⁷ beads/mL, per 1 × 10⁵ cells) for 48 h or for the indicated durations. For rescue experiments, SL nTregs were treated with the ChKα inhibitor RSM932A [1 µM; Sigma-Aldrich] or recombinant human TGF-β (20 ng/mL; BioLegend) during the 48 h restimulation period. Expanded HD nTregs (hereafter “Tregs”) were treated with the FBP1 inhibitor (FBP1i; 2,5-dichloro-N-(5-chloro-2-benzoxazolyl)-benzenesulfonamide; 100 µM; Cayman Chemical) for the indicated times. Additional treatments included: RSM932A (1 µM; Sigma-Aldrich); 2-deoxyglucose (2-DG; 2 mM; Sigma-Aldrich); sodium lactate (5 mM; Sigma-Aldrich); sodium oxamate (5 mM; Sigma-Aldrich); acetylcholine (1 mM; Sigma-Aldrich), betaine (1 mM; Sigma-Aldrich), phosphocholine (1 mM; Sigma-Aldrich) and CDP-choline (1 mM; Sigma-Aldrich) with or without Lipofectamine 2000 Reagent (Thermo Fisher Scientific); recombinant human TGF-β (20 ng/mL; BioLegend); and type I Interferons (IFN-α and IFN-β, 1,000 U/mL; BioLegend).

### T cell suppression assays

Suppressive function was assessed by co-culturing CellTrace Violet (CTV; Thermo Fisher Scientific)-labeled CD3⁺ CD4⁺ CD25^-^ CD127^hi^ CD45RA⁺ effector T cells (Teffs; 5 × 10⁴) with Tregs (5 × 10⁴) at a 1:1 ratio for 72 h in the presence of Dynabeads Human T-Activator CD3/CD28 (Thermo Fisher Scientific) at a bead-to-cell ratio of 1:1 (2.5 µL of bead suspension, 4 × 10⁷ beads/mL, per 1 × 10⁵ total cells). Teff proliferation was quantified by flow cytometry based on CTV dilution. The percentage of suppression was calculated as [1 − (% proliferating Teffs in co-culture with Tregs / % proliferating Teffs cultured alone)] × 100.

### Flow cytometry and intracellular staining

For surface staining, cells were incubated with fluorochrome-conjugated antibodies against CD3 (clone UCHT1), CD4 (clone OKT4), CD25 (clone BC96), CD127 (clone A019D5), GARP (clone 7B11), LAP (clone TW4-2F8), OX40 (clone Ber-ACT35), FCRL3 (clone H5/FcRL3) and TLR5 (clone S16021I) (all from BioLegend) in FACS buffer consisting of PBS supplemented with 2% fetal bovine serum (FBS) and 2 mM EDTA. Cell viability was assessed using 7-AAD. For intracellular staining, cells were stained with fixable viability dye eFluor 780 (eBioscience), followed by fixation and permeabilization using the Foxp3/Transcription Factor Staining Buffer Set (eBioscience), according to the manufacturer’s instructions. Intracellular expression of FOXP3 (clone 206D), granzyme A (GZMA; clone CB9), perforin (PRF1; clone dG9), and GATA3 (clone 16E10A23) was assessed by flow cytometry using antibodies from BioLegend. Protein phosphocholination was detected using the TEPC-15 mouse IgA monoclonal antibody (Sigma-Aldrich), followed by an Alexa Fluor 488-conjugated anti-mouse IgA secondary antibody (Thermo Fisher Scientific). For proliferation analysis, cells were incubated with 5-ethynyl-2′-deoxyuridine (EdU, 10 μM; Thermo Fisher Scientific) during the final 24 h of culture, and EdU incorporation was detected using the Click-iT EdU Flow Cytometry Assay Kit (Thermo Fisher Scientific), according to the manufacturer’s instructions. Mitochondrial activity and mass were assessed by staining live cells with MitoTracker Deep Red FM (500 nM; Cell Signaling Technology) and MitoTracker Green FM (100 nM; Cell Signaling Technology), respectively, for 30 min at 37°C, protected from light. Following incubation, cells were washed with PBS and analyzed by flow cytometry. Mitochondrial reactive oxygen species (ROS) production was assessed by staining cells with MitoSOX Red Mitochondrial Superoxide Indicator (5 µM; Thermo Fisher Scientific) in Hank’s balanced salt solution (HBSS) containing calcium and magnesium for 10 min at 37°C, protected from light. Cells were subsequently washed and immediately analyzed by flow cytometry. Samples were acquired on an Aurora spectral flow cytometer (Cytek Biosciences) and analyzed using FlowJo software (BD Biosciences).

### FOXP3 TSDR methylation analysis

The methylation status of the Treg-specific demethylated region (TSDR) within the FOXP3 locus was determined as previously described^116^. Briefly, genomic DNA was isolated from FACS-sorted nTregs and subjected to sodium bisulfite conversion using the EZ DNA Methylation-Direct Kit (Zymo Research). TSDR methylation was assessed by methylation-specific quantitative PCR using iQ SYBR Green Supermix (Bio-Rad). Methylation-specific primers were 5′-CGATAGGGTAGTTAGTTTTCGGAAC-3′ (forward) and 5′-CATTAACGTCATAACGACCGAA-3′ (reverse), whereas demethylation-specific primers were 5′-TAGGGTAGTTAGTTTTTGGAATGA-3′ (forward) and 5′-CCATTAACATCATAACAACCAAA-3′ (reverse). The percentage of TSDR methylation was calculated from the relative abundance of methylated and demethylated alleles, as determined by their respective cycle threshold (Ct) values. Because FOXP3 is located on the X chromosome, methylation values were corrected for donor sex to account for X-chromosome inactivation in female donors.

### CRISPR-mediated gene knockout and activation

For CRISPR-mediated gene knockout, 2.5 × 10⁵ expanded nTregs (hereafter referred to as Tregs) were electroporated with ribonucleoprotein (RNP) complexes consisting of 10 µg TrueCut Cas9 Protein v2 (Thermo Fisher Scientific) and synthetic single-guide RNAs (sgRNAs; 3.3 µM final concentration) targeting FBP1 (GCAGCCGGCTACGCACTGTA), LRRC32 (GCCCAGTTCCAGTGTCTCCA), or CHKA (CCTACCTGTTGTTTCTTGGT) (all from Horizon Discovery). Electroporation was performed using the Neon Transfection System (Thermo Fisher Scientific) with a 10 µL Neon tip and Buffer T, applying a single pulse at 1,400 V for 30 ms. Gene knockout efficiency was assessed by immunoblotting and/or RT-qPCR. For CRISPR-mediated transcriptional activation (CRISPRa), 2.5 × 10⁵ Tregs were electroporated with CRISPRmod CRISPRa dCas9-VPR mRNA (2 µg, Horizon Discovery) and gene-specific crRNAs targeting FBP1 (CTACCCCGCGGACCAGACCG), TLR5 (GCAGCTCAGGGTTTTCTCTG) or FCRL3 (GGAGCTGCATGCAGAACCAA), complexed with trans-activating CRISPR RNA (tracrRNA; final crRNA/tracrRNA concentration, 5 µM; Horizon Discovery). Electroporation was performed using the Neon Transfection System (Thermo Fisher Scientific) at 1,400 V for 30 ms with a single pulse. Mock-electroporated cells receiving dCas9-VPR mRNA and tracrRNA without gene-specific crRNA served as controls. For FBP1 CRISPRa experiments, cells were rested for 24 h following electroporation and subsequently restimulated with anti-CD3/CD28 Dynabeads for 48 h before FOXP3 expression was assessed by flow cytometry. For TLR5 and FCRL3 CRISPRa experiments, cells were rested for 24 h following electroporation and subsequently stimulated with flagellin (Flg; 100 ng/mL; InvivoGen) or secretory IgA (sIgA; 25 µg/mL; Athens Research & Technology), respectively. Flg stimulation was performed in the presence or absence of anti-CD3/CD28 Dynabeads and, where indicated, in the presence of the class IIa HDAC inhibitor TMP269 (5 µM; Cayman Chemical), recombinant human Sonic Hedgehog (Shh; 500 ng/mL; R&D Systems), or the Smoothened agonist SAG21k (100 nM; Tocris Bioscience).

### Reverse transcription–quantitative PCR (RT-qPCR)

Cell lysates and cDNA were prepared directly from cells (1 × 10⁵) using the TaqMan Fast Advanced Cells-to-CT Kit (Thermo Fisher Scientific), according to the manufacturer’s instructions. Briefly, cells were washed with PBS and lysed using the provided lysis solution supplemented with DNase I. Following a 5-min incubation at room temperature, stop solution was added, and cell lysates were subjected to reverse transcription using the supplied reagents without prior RNA purification. For RT-qPCR, 2 µL of cDNA per reaction was amplified using TaqMan Fast Advanced Master Mix (Thermo Fisher Scientific) and FAM-labeled TaqMan Gene Expression Assays (Thermo Fisher Scientific) specific for FOXP3, FBP1, LRRC32, CHKA, GLI1, PTCH1, HDAC9, and GZMA. Reactions were performed on a CFX96 Touch Real-Time PCR Detection System (Bio-Rad). Gene expression was normalized to ACTB as the endogenous reference gene and expressed as 2⁻ΔCt or, when calculated relative to the indicated control condition, as fold changes using the comparative Ct (2⁻ΔΔCt) method.

### ChK activity assay

Choline kinase (ChK) enzymatic activity was assessed in cell lysates at the indicated time points using the ADP-Glo Kinase Assay (Promega), adapted to measure choline-dependent ATP consumption. Briefly, cell lysates containing 2 µg of total protein were incubated in 25 µL reaction volumes containing ATP (50 µM) in kinase reaction buffer, in the presence or absence of choline (1 mM). Reactions were incubated for 30 min at room temperature, followed by the addition of 25 µL of ADP-Glo Reagent to terminate kinase activity and deplete residual ATP. After 30 min at room temperature, 50 µL of Kinase Detection Reagent was added to convert the generated ADP into ATP for luciferase-based luminescence detection. Luminescence was monitored at 20-s intervals for 15 min. Choline-dependent kinase activity was calculated by subtracting the luminescence signal obtained in the absence of choline from that measured in the presence of choline.

### Cytometric Bead Array (CBA)

Cytokine concentrations in culture supernatants were measured using a cytometric bead array (CBA) assay (BD Biosciences) according to the manufacturer’s instructions. Concentrations were calculated from standard curves generated using recombinant cytokine standards.

### Seahorse extracellular flux analysis

Oxygen consumption rate (OCR) and extracellular acidification rate (ECAR) were measured using a Seahorse XF96 Extracellular Flux Analyzer (Agilent Technologies). Briefly, 1 × 10⁵ Tregs per well were seeded in Seahorse XF96 cell culture microplates precoated with Cell-Tak (Corning, 3.5 µg/cm²) and centrifuged at 200 × g for 1 min without braking to facilitate cell attachment. Cells were equilibrated in Seahorse assay medium (pH 7.4) for 45–60 min at 37°C in a non-CO₂ incubator before analysis. Glycolytic function was assessed using the Seahorse XF Glycolysis Stress Test in glucose-free Seahorse XF assay medium supplemented with 2 mM glutamine. ECAR was measured at baseline and following sequential injections of glucose (10 mM), oligomycin (1 µM), and 2-deoxy-D-glucose (2-DG, 50 mM). Mitochondrial respiration was assessed using the Seahorse XF Cell Mito Stress Test in Seahorse XF assay medium supplemented with 10 mM glucose, 2 mM glutamine, and 1 mM sodium pyruvate. OCR was measured at baseline and following sequential injections of oligomycin (1 µM), FCCP (1 µM), and rotenone (0.5 µM).

### Glucose uptake

Glucose uptake was assessed by flow cytometry using the fluorescent glucose analog 2-[N-(7-nitro-2,1,3-benzoxadiazol-4-yl) amino]-2-deoxy-D-glucose (2-NBDG; Thermo Fisher Scientific). Briefly, Tregs were washed with PBS and resuspended in glucose-free RPMI 1640 medium containing 50 µM 2-NBDG. Cells were incubated for 30 min at 37°C, protected from light, washed twice with ice-cold PBS, and immediately analyzed by flow cytometry. Glucose uptake was quantified as the median fluorescence intensity (MFI) of 2-NBDG in viable cells, using unstained cells as negative controls. Relative glucose uptake (%) was calculated as (2-NBDG MFI of treated cells / 2-NBDG MFI of vehicle-treated cells) × 100, with vehicle-treated Tregs set to 100%.

### Lactate production

Lactate concentrations in Treg culture supernatants were measured using a colorimetric Lactate Assay Kit (Sigma-Aldrich) according to the manufacturer’s instructions. Briefly, cell-free culture supernatants were collected and diluted as necessary in lactate assay buffer. Samples and lactate standards were transferred to 96-well plates and incubated with the supplied lactate enzyme mix and lactate probe for 30 min at room temperature, protected from light. Absorbance was measured at 570 nm using a microplate reader, and lactate concentrations were calculated from a standard curve generated using known concentrations of L-lactate. Relative lactate secretion (%) was calculated as (lactate concentration in treated-cell supernatants / lactate concentration in vehicle-treated-cell supernatants) × 100, with vehicle-treated Tregs set to 100%.

### Western blotting and immunoprecipitation (IP)

Tregs were harvested, washed with ice-cold PBS, and lysed in RIPA buffer (Thermo Fisher Scientific) for Western blotting or IP lysis buffer (Thermo Fisher Scientific) for immunoprecipitation, both supplemented with Halt Protease and Phosphatase Inhibitor Cocktail (Thermo Fisher Scientific, #78442). Lysates were clarified by centrifugation at 14,000 × g for 15 min at 4°C, and protein concentrations were determined using a BCA assay (Thermo Fisher Scientific). For Western blotting, equal amounts of protein (10 µg) were mixed with 5x Pierce Lane Marker Reducing Sample Buffer (Thermo Fisher Scientific), separated by SDS-PAGE, and transferred onto PVDF membranes (Bio-Rad). Membranes were blocked with 5% BSA in Tris-buffered saline containing 0.1% Tween-20 (TBST) and incubated overnight at 4°C with primary antibodies against FOXP3 (Cell Signaling Technology, #12632), FBP1 (Proteintech, #12842-1-AP or #68446-1-Ig), GARP/LRRC32 (Cell Signaling Technology, #83565), phospho-SMAD2 (Ser465/467; Cell Signaling Technology, #3108), phospho-STAT6 (Tyr641; Cell Signaling Technology, #9361), histone H3 lysine 18 lactylation (H3K18la; PTM Bio, #PTM-1406RM), STAT5A/B (Proteintech, #13179-1-AP), phospho-STAT5A/B (Tyr694/Tyr699; Proteintech, #28949-1-AP), phosphotyrosine (Cell Signaling Technology, #9411), CHKA (Proteintech, #19537-1-AP), SLC44A1 (Cell Signaling Technology, #65178), phospho-IKKα/β (Ser176/180; Cell Signaling Technology, #2697), IκBα (Cell Signaling Technology, #9242), β-actin (Cell Signaling Technology, #4967), HDAC9 (Proteintech, #28334-1-AP), or phosphorylcholine (clone TEPC-15; Sigma-Aldrich, #M1421). OXPHOS complexes were analyzed using the Total OXPHOS Blue Native WB Antibody Cocktail (Abcam, #ab110412). Following washing with TBST, membranes were incubated with species– and isotype-appropriate poly-HRP-conjugated secondary antibodies (Thermo Fisher Scientific), and protein bands were visualized using Amersham ECL Detection Reagents (Cytiva). For immunoprecipitation, clarified lysates (150 µg) were incubated overnight at 4°C with anti-STAT5A/B (Proteintech, #13179-1-AP) or anti-CHKA (Proteintech, #19537-1-AP) antibodies under gentle rotation. Immune complexes were captured using Protein A/G Magnetic Agarose Beads (Thermo Fisher Scientific), washed with ice-cold IP lysis buffer, eluted in SDS sample buffer, separated by SDS-PAGE, and transferred onto PVDF membranes. Immunoprecipitated proteins were detected using the indicated primary antibodies and TrueBlot ULTRA HRP-conjugated secondary antibodies (Rockland Immunochemicals) to minimize interference from denatured immunoprecipitating antibody heavy and light chains.

### LC–MS metabolomics

For steady-state metabolomic profiling, metabolites were extracted from Tregs using 80% methanol, dried, and reconstituted in water prior to LC–MS analysis. For choline flux studies, Tregs were cultured in the presence or absence of FBP1i with ¹³C₃-choline (25 µM; MedChemExpress) and harvested at the indicated time points for targeted metabolomic analysis. LC–MS analysis was performed using an Exploris 240 Orbitrap mass spectrometer coupled to a Vanquish ultra-high-performance liquid chromatography (UHPLC) system (Thermo Scientific), operating in positive and negative ionization modes with polarity switching. Metabolites were separated on a SeQuant ZIC-pHILIC column (2.1 × 150 mm, 5 µm particle size; MilliporeSigma) equipped with a matching guard column (2.1 × 20 mm), at a flow rate of 150 µL/min. Mobile phase A consisted of 100% acetonitrile, whereas mobile phase B contained 20 mM ammonium acetate and 0.1% ammonium hydroxide. Metabolites were separated using a gradient from 85% to 30% mobile phase A. Metabolite abundances were determined from integrated peak areas and normalized to cell number. Sparse partial least squares discriminant analysis (sPLS-DA) was performed to assess global differences in metabolic profiles between experimental groups. Differential metabolite abundance was visualized using volcano plots, and metabolic pathway enrichment analysis was performed to identify pathways perturbed by FBP1i. For isotope tracing experiments, isotopologue distributions were corrected for natural isotope abundance, and incorporation of ¹³C₃-choline into downstream metabolites was quantified at the indicated time points.

### Bulk RNA sequencing

#### Sample preparation

Tregs were either treated with vehicle or FBP1i (100 µM; Cayman Chemical) or subjected to TLR5 CRISPRa as described above, followed by stimulation with flagellin (Flg; 100 ng/mL; InvivoGen) for 18 h. Total RNA was extracted using the RNeasy Micro Kit (QIAGEN), including on-column DNase digestion, and RNA quality was assessed using the RNA 6000 Pico Kit (Agilent Technologies). Poly(A)-enriched RNA-seq libraries were prepared from 100 ng of total RNA using the KAPA mRNA HyperPrep Kit (KAPA Biosystems), with 15 cycles of PCR amplification, according to the manufacturer’s instructions. Library quality and concentration were assessed using the High Sensitivity DNA Kit (Agilent Technologies). Individual libraries were pooled at equimolar concentrations, followed by an additional 1× bead-based purification to remove adapter dimers. The pooled libraries were quantified using the KAPA Library Quantification Kit (KAPA Biosystems) and sequenced on an Illumina NextSeq 500 platform to generate 75-bp paired-end reads. Raw sequencing reads were assessed for quality using FastQC, followed by adapter trimming and quality filtering using Cutadapt. Trimmed reads were aligned to the human reference genome (GRCh38) using HISAT2. Alignment files were sorted by read name using SAMtools, and gene-level read counts were generated using HTSeq-count. Downstream analyses were performed in R using the DESeq2 package^117^ for normalization, estimation of size factors and dispersion, and differential gene expression analysis.

#### Data analysis

All sequenced reads were assessed for quality using FastQC^118^. Filtering of low-quality bases (<20), poly-A and adapter trimming were performed using Cutadapt^119^. Trimmed reads were aligned to the human reference genome (GRCh38) using HISAT2^120^. Quantification of reads to obtain counts per gene (GENCODE v27) was performed using HTSeq-count^121^. Counts were analyzed in R using the DESeq2 package^117^ for normalization, estimation of size factors and dispersion, and differential gene expression analysis; adjusted P values were calculated using the Benjamini–Hochberg false discovery rate. The ComplexHeatmap package^122^ was used to generate heatmap plots.

### scRNA sequencing

#### Sample preparation

For the “resting” dataset, sorted live CD4⁺ T cells were resuspended in PBS supplemented with 0.2% non-acetylated bovine serum albumin (BSA; Miltenyi Biotec), and cell viability was assessed by trypan blue staining using a Countess FL II automated cell counter (Thermo Fisher). scRNA-seq libraries for this dataset were generated as previously described^26^. For the “activated 24h” dataset, sorted CD4⁺ T cells were stimulated for 24 hours with human CD3/CD28 activation beads (Thermo Fisher). For both datasets, 50,000 cells were loaded for capture on a 10x Chromium system using the Chromium Single Cell 3′ Reagent Kit v3 (10x Genomics). Following capture and lysis, cDNA was amplified according to the manufacturer’s recommendations and sequenced on a single lane of an Illumina NovaSeq 6000 to a depth of 50,000 reads per cell. For the restimulated experiments, expanded nTregs from healthy donors (n = 4), HL patients (n = 3), and SL patients (n = 8) were restimulated for 48 h with human CD3/CD28 activation beads (Thermo Fisher). Following restimulation, cells were fixed in a formaldehyde-based Fix and Perm Buffer (GEM-X Flex Sample Preparation v2 Kit; 10x Genomics) for 1 hr at room temperature and quenched, per the manufacturer’s recommended protocol. Fixed cells were stored at −80°C until library preparation. Fixed cells were then subjected to overnight probe hybridization (16–24 h) using the Chromium Fixed RNA Kit, Human Transcriptome (10x Genomics), followed by GEM generation and in-GEM barcoding on a Chromium X system, post-GEM recovery, pre-amplification PCR, and library construction according to the manufacturer’s user guide (Chromium GEM-X Fixed RNA Profiling). Sequence reads were demultiplexed and processed using Cell Ranger (10x Genomics, v11.0.0; GRCh38 reference) with default cell calling, and count matrices were generated from the fixed RNA profiling probe panel.

#### Data analysis of “resting” and “activated 24h” blood nTreg datasets

We analyzed sorted CD4^+^ T cells from both “resting” and “activated 24h” conditions following the Seurat guided-clustering workflow^123^. Analysis of the “resting” dataset has been previously described^26^. For the “activated 24h” dataset, quality filtering was first applied to remove cells with abnormal RNA abundance (nFeature_RNA ≤500 or ≥5500) or mitochondrial percentage (≥10%), followed by normalization, variable feature selection, scaling and regressing out percent.mt and nCount_RNA, and principal component analysis (PCA). Sample-level batch integration was then performed using Harmony^124^ and the first 20 Harmony-corrected cell embeddings were used for UMAP^125^ and clustering analysis. To improve clustering resolution, we extracted memory and Treg clusters and performed an additional round of subclustering analysis^126^, which led to the final CD4^+^ memory-regulatory T cells object comprising 58,828 cells across 9 clusters, including a TLR5^+^ nTreg cluster 2, an mTreg cluster 6, and a Th2 cluster 8. Naïve Treg clusters from paired samples across activated and non-activated conditions were selected for further analysis. Pseudobulk analysis was performed by combining counts from paired activated and non-activated samples. Normalization was performed using calcNormFactors from edgeR^127^. SLE samples were classified into HL and SL groups based on principal component analysis (PCA), with samples having PC1 scores > 0 classified as SL Tregs and the remaining samples classified as HL Tregs. Differential gene expression analysis was performed using limma^128^, adjusting for donor effect.

#### Data analysis of the restimulated, expanded nTreg dataset

Analysis of nTreg scRNA-seq data was performed following the Seurat guided-clustering workflow10. Cells with abnormal RNA abundance (nFeature_RNA ≤1400 or ≥7000) or high mitochondrial percentage (>10%) were filtered out, followed by normalization, variable feature selection, scaling and regressing out percent.mt and nCount_RNA, and principal component analysis (PCA). Sample-level batch integration was performed using Harmony11 and the first 20 Harmony-corrected cell embeddings were used for UMAP12 and clustering analysis with a resolution of 0.3, which resulted in 7 unique clusters across 223,551 Treg cells. The RunFindAllMarkers function from Ragas^126^ was used to obtain markers among Treg subclusters.

#### Data analysis of the AMP dataset

We also re-analyzed kidney scRNA-Seq data from the Accelerating Medicines Partnership (AMP)^129,130^ using a processed T-NK object kindly provided by Dr. Arnon Arazi. Briefly, 9 clusters (0, 3, 7, 9, 10, 12, 14, 16, 22) corresponding to CD4^+^ T cells were selected to perform reclustering analysis following the Seurat guided-clustering workflow, including variable feature selection, scaling, PCA, followed by sample-level Harmony batch integration and finally UMAP and clustering on the first 30 Harmony-corrected embeddings. After removing two CD8^+^ clusters, the remaining cells underwent a second round of reclustering on reduced Harmony embeddings (n = 10) resulting in 11 final clusters.

### CUT&RUN-qPCR and CUT&RUN sequencing

For analysis of STAT5 and H3K27 acetylation (H3K27ac) at the LRRC32 distal enhancer (dEnh)^74^, Tregs were treated with vehicle or FBP1i (100 µM) for 18 h. For analysis of H3K27ac at the FBP1 enhancer, Tregs were subjected to TLR5 CRISPRa as described above and subsequently stimulated with flagellin (Flg; 100 ng/mL; InvivoGen) with or without TMP269 (5 µM; Cayman Chemical). 1 × 10^5^ cells were then subjected to cleavage under targets and release using nuclease (CUT&RUN) with the Hyperactive pA/G-MNase CUT&RUN Assay Kit for PCR/qPCR (Vazyme, HD103), according to the manufacturer’s instructions. Briefly, cells were immobilized on concanavalin A-coated magnetic beads, permeabilized, and incubated with antibodies against STAT5A/B (RRID: AB_2737403; Cell Signaling Technology) or H3K27ac (RRID: AB_2561016; Active Motif). Antibody-bound chromatin was subsequently incubated with protein A/G–micrococcal nuclease (pA/G-MNase), and targeted DNA cleavage was initiated by calcium addition. Following digestion, released DNA fragments were purified and subjected to either quantitative PCR (CUT&RUN-qPCR) or next-generation sequencing (CUT&RUN-seq). For CUT&RUN-qPCR, enrichment at the LRRC32 dEnh was assessed using three independent primer pairs: primer pair #1, forward 5′-AAGTTATTTCCTTCGTATGCTGC-3′ and reverse 5′-GGATAACAGCTAGCCTCAAGC-3′; primer pair #2, forward 5′-AGTTATTTCCTTCGTATGCTGC-3′ and reverse 5′-CTGGATAACAGCTAGCCTCAAG-3′; and primer pair #3, forward 5′-CTAATAAAGTTATTTCCTTCG-3′ and reverse 5′-TGCTGGATAACAGCTAGCCT-3′. H3K27 acetylation at the FBP1 enhancer^90^ was assessed using the following primers: forward 5′-TCTCCTCCCGAAGTCACTGT-3′ and reverse 5′-ATCTCCCTCCCTTTTGGTTG-3′. Quantitative PCR was performed using SYBR Green chemistry, and target enrichment was normalized to the spike-in DNA control included in the kit. Relative enrichment was calculated using the 2^−ΔΔCt^ method, with the corresponding control samples serving as the reference. For CUT&RUN-seq, purified DNA fragments were used to prepare Illumina-compatible sequencing libraries, followed by paired-end sequencing on an Illumina platform. Paired-end sequencing data were processed using the nf-core/cutandrun pipeline (v3.2.2) implemented in Nextflow (v24.04.4). Reads were aligned to the human reference genome (GRCh38/hg38) using Bowtie2, and mitochondrial reads were excluded from downstream analysis. Exogenous lambda DNA was used for spike-in normalization, and spike-in-normalized bedGraph and BigWig files were generated for quantitative comparisons. STAT5 peaks were identified using MACS2 in narrow-peak mode (q = 0.001), whereas H3K27ac peaks were called in broad-peak mode (broad cutoff = 0.05). Union peak sets across vehicle– and FBP1i-treated samples were generated using BEDTools merge, and regions co-occupied by STAT5 and H3K27ac were identified using BEDTools intersect, requiring at least 1-bp overlap. Spike-in-normalized enrichment was quantified from normalized bedGraph signal as the integrated signal across each genomic interval divided by its width. Genome-wide heatmaps and aggregate profiles were generated using deepTools (v3.5.6), with signal calculated within ±3 kb of peak centers using 50-bp bins. Changes in chromatin occupancy were expressed as log₂ fold changes in normalized enrichment between FBP1i– and vehicle-treated samples. For locus-specific analysis, CUT&RUN peaks overlapping Treg-specific regulatory elements associated with LRRC32 were identified using ENCODE annotations and BEDTools. LRRC32 distal enhancer region (chr11:76,586,431–76,600,121; hg38) was defined as previously described^74^. Normalized STAT5 and H3K27ac enrichment was quantified at these regulatory regions.

## Data availability

RNA-seq, scRNA-seq, and CUT&RUN-seq data generated in this study have been deposited in the Gene Expression Omnibus (GEO) under accession numbers GSE354373, GSE346714, GSE346474, GSE345653, and GSE285773. GSE285773^26^ is publicly available, whereas the remaining datasets will be made publicly available upon publication.

## Statistical analysis

Comparisons between two groups with approximately normal distributions were performed using two-tailed Welch’s t-tests, which do not assume equal variances. Paired comparisons were performed using paired two-tailed Student’s t-tests. Where indicated, one-tailed unpaired Student’s t-tests were used. Multiple-group comparisons were performed using one-way ANOVA followed by Tukey’s post hoc test. Continuous clinical and laboratory variables were compared between HL and SL groups using the two-tailed Mann–Whitney U test. Categorical variables, including autoantibody positivity and medication use, were compared using Fisher’s exact test. Correlations were assessed using Pearson’s correlation coefficient. Data are presented as mean ± SEM unless otherwise indicated. Normality of distributions was assessed using the Shapiro–Wilk test. For RNA-seq analyses, P values were adjusted for multiple comparisons using the Benjamini–Hochberg false discovery rate correction. Statistical significance was defined as P < 0.05. Sample sizes, statistical tests, and significance thresholds are indicated in the corresponding figure legends.

---

**Figure S1.**
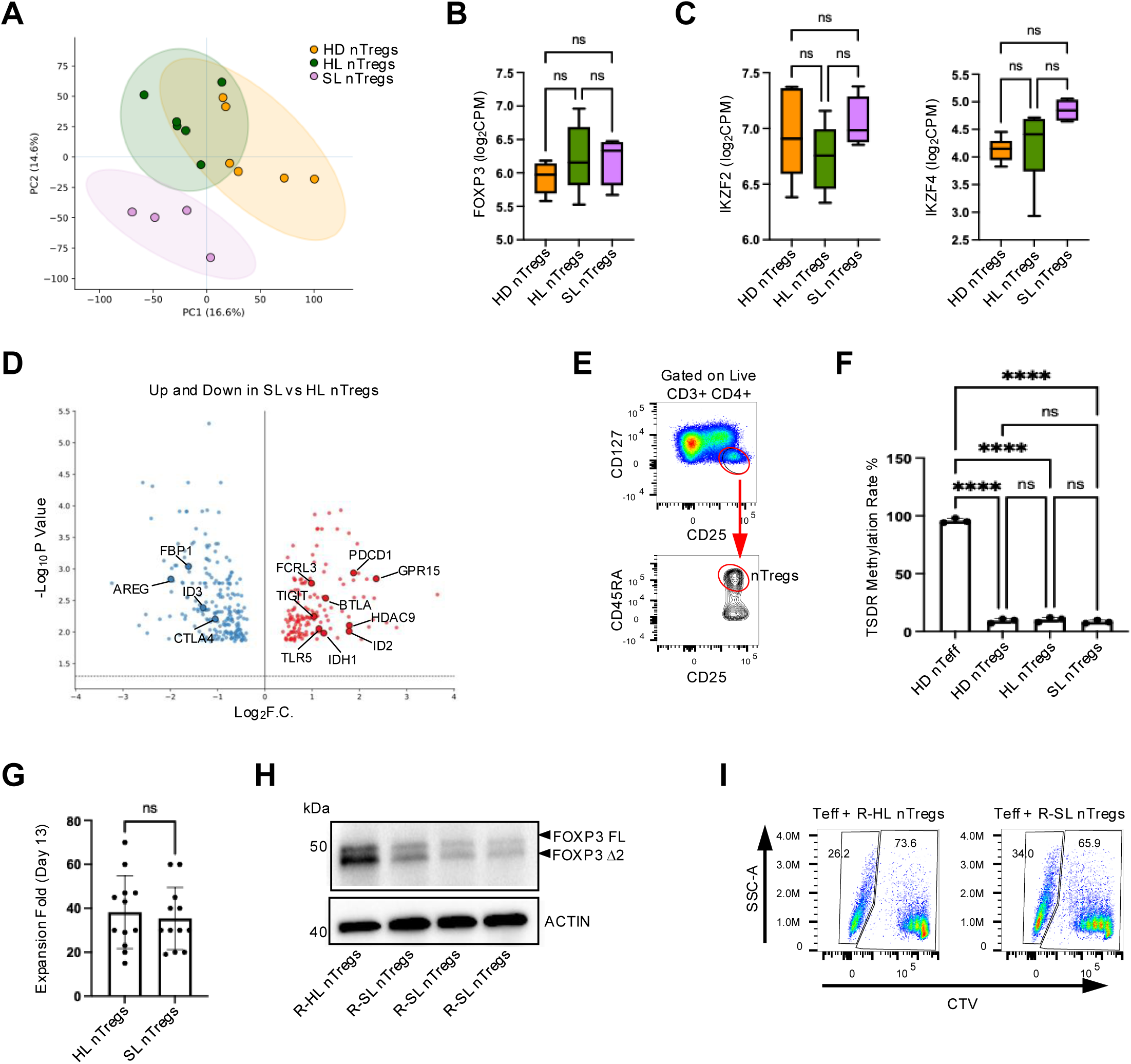
Transcriptional and functional characterization of HL and SL nTregs. Related to Figure 1. (**A**) Principal component analysis (PCA) of pseudobulk nTreg transcriptional profiles from HD, HL, and SL donors. **(B–C)** Expression of the Treg lineage-associated transcription factors FOXP3, IKZF2, and IKZF4 in HD, HL, and SL nTregs (one-way ANOVA). **(D)** Volcano plot showing genes upregulated and downregulated in SL relative to HL nTregs; selected genes associated with Treg function, metabolism, and microbial/mucosal sensing are indicated. **(E)** Representative gating strategy for isolation of nTregs from live CD3⁺ CD4⁺ T cells based on CD25, CD127, and CD45RA expression. **(F)** FOXP3 Treg-specific demethylated region (TSDR) methylation in HD, HL, and SL nTregs (one-way ANOVA). **(G)** Fold expansion of HL and SL nTregs at day 13 of culture (Welch’s t-test). **(H)** Immunoblot analysis of full-length FOXP3 (FOXP3 FL) and the FOXP3Δ2 isoform in R-HL and R-SL nTregs. **(I)** Representative flow cytometry plots showing recovery of CTV-labeled Teff and nTregs following suppression assays with R-HL or R-SL nTregs. *P < 0.05, **P < 0.01, ***P < 0.001, ****P < 0.0001; ns, not significant.

**Figure S2.**
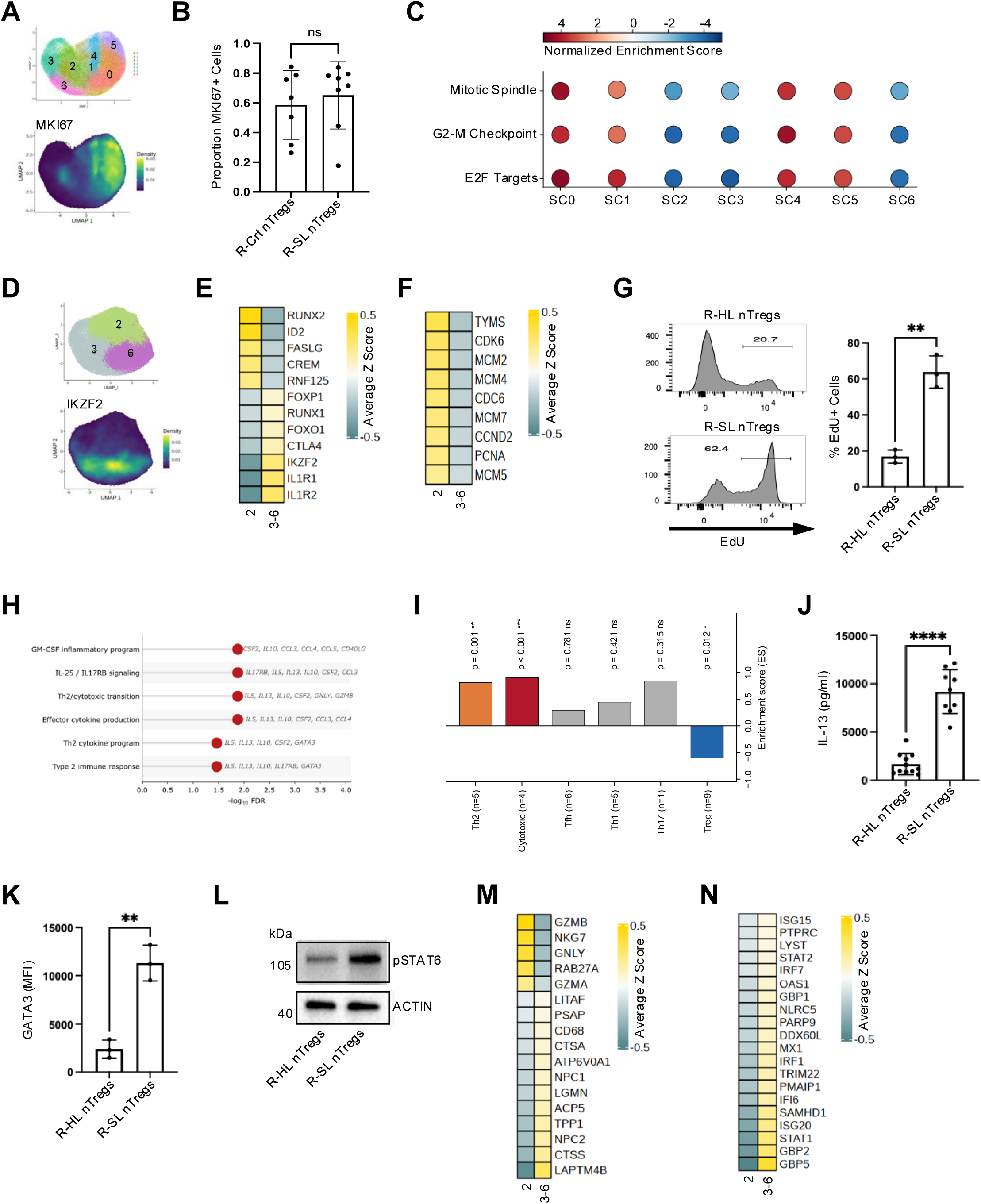
Transcriptional and functional characterization of the R-SL Ex-Treg state. Related to Figure 1. (**A**) UMAP of restimulated nTregs identifying seven transcriptionally distinct subclusters (SC0–SC6), with feature plot showing MKI67 expression. **(B)** Proportion of MKI67^high^ cells in R-control (R-HD and R-HL) and R-SL nTregs (Welch’s t-test). **(C)** Gene set enrichment analysis of cell-cycle programs (mitotic spindle, G2-M checkpoint, E2F targets) across subclusters, shown as normalized enrichment scores. **(D)** UMAP showing IKZF2 expression within MKI67^low^ subclusters (SC2, SC3, SC6). **(E)** Heatmap showing expression of FOXP3-regulated genes in SC2 relative to SC3 and SC6. **(F)** Heatmap of genes associated with DNA replication and G1/S-phase progression in SC2 relative to SC3 and SC6. **(G)** Representative EdU incorporation profiles and quantification of EdU⁺ cells in R-HL and R-SL nTregs (Welch’s t-test). **(H)** Pathway enrichment analysis of genes upregulated in SC2, highlighting pathways associated with type 2 immune responses and Th2-related signaling. **(I)** Gene-set enrichment of canonical T-helper lineage signatures in SC2 relative to SC3 and SC6 differentially expressed genes (946 genes ranked by log2FC; weighted Kolmogorov–Smirnov statistic). **(J)** IL-13 concentration in supernatants from R-HL and R-SL nTregs (Welch’s t-test). **(K)** GATA3 expression in R-HL and R-SL nTregs (Welch’s t-test). **(L)** Immunoblot analysis of phosphorylated STAT6 (pSTAT6) in R-HL and R-SL nTregs. **(M)** Heatmap showing expression of cytotoxic and endolysosomal-associated genes in SC2 relative to SC3 and SC6. **(N)** Heatmap showing expression of interferon-stimulated genes (ISGs) in SC2 relative to SC3 and SC6. *P < 0.05, **P < 0.01, ***P < 0.001, ****P < 0.0001; ns, not significant.

**Figure S3.**
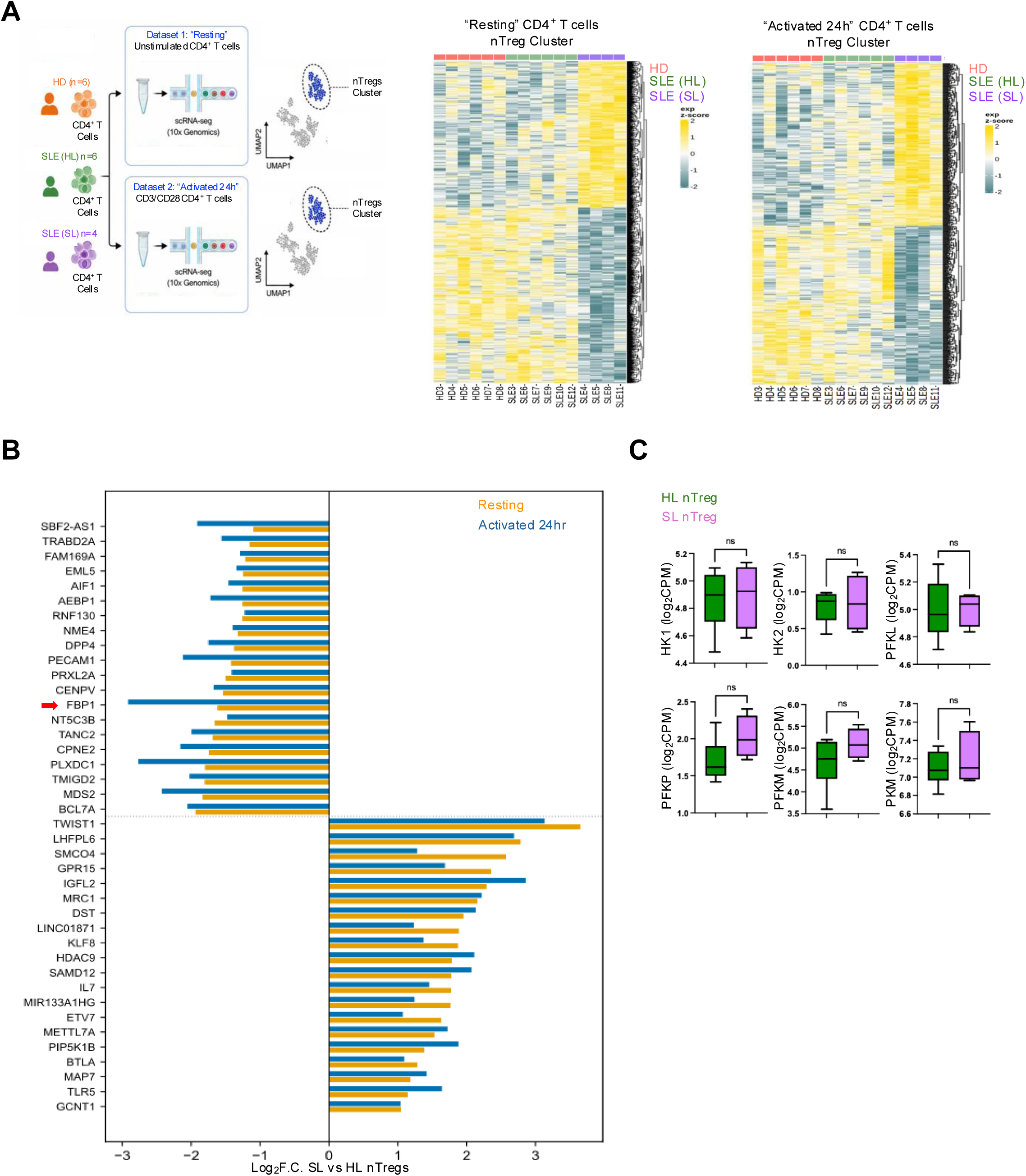
The SL nTreg transcriptional state persists after short-term activation. Related to Figures 2. (**A**) Schematic of the paired single-cell CD4⁺ T-cell datasets used to compare HL and SL nTregs at steady state (“resting”) and after 24 hr of anti-CD3/CD28 stimulation (“activated 24h”); donor-level pseudobulk differential expression analysis was performed within each activation state (HD, n = 6; HL, n = 6; SL, n = 4). Heatmap showing that donors classified as SL at rest retain the SL transcriptional state after 24 hr of activation. **(B)** Log₂ fold changes (SL versus HL nTregs) in the resting and activated 24h datasets for the top 20 genes upregulated and downregulated in SL nTregs; FBP1 is highlighted among the genes consistently downregulated in SL nTregs across both conditions. **(C)** Expression of the glycolytic enzymes HK1, HK2, PFKL, PFKM, PFKP, and PKM in HL and SL nTregs (Welch’s t-test). *P < 0.05, **P < 0.01, ***P < 0.001, ****P < 0.0001; ns, not significant.

**Figure S4.**
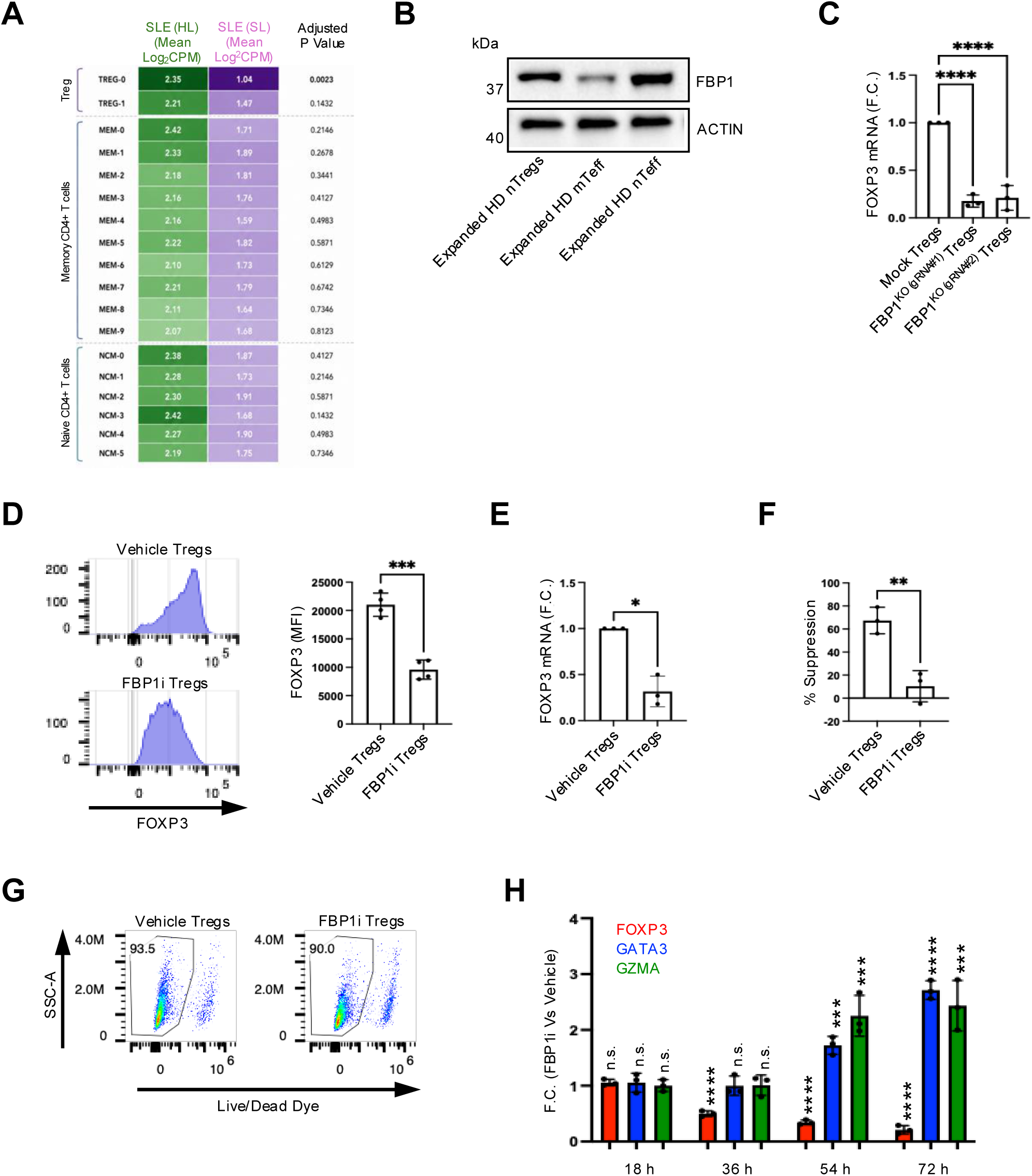
FBP1 loss selectively destabilizes the Treg lineage. Related to Figure 2. (**A**) Mean FBP1 expression across naïve and memory CD4⁺ T-cell SCs from Balasubramanian et al.^26^. **(B)** Immunoblot analysis of FBP1 expression in expanded nTregs, memory CD4⁺ T effector cells (mTeff), and naïve CD4⁺ T effector cells (nTeff). (**C)** Relative FOXP3 mRNA expression following CRISPR/Cas9-mediated FBP1 deletion (Welch’s t-test). **(D)** Representative flow cytometry histograms and quantification of FOXP3 expression in vehicle– and FBP1i-treated Tregs (Welch’s t-test). **(E**) Relative FOXP3 mRNA expression in vehicle– and FBP1i-treated Tregs (Welch’s t-test). **(F)** Suppressive activity of vehicle– and FBP1i-treated Tregs (Welch’s t-test). **(G)** Representative viability analysis of vehicle– and FBP1i-treated Tregs. **(H)** Time-course analysis of FOXP3, GATA3, and GZMA expression following FBP1 inhibition, expressed as fold change relative to vehicle-treated cells (Welch’s t-test). *P < 0.05, **P < 0.01, ***P < 0.001, ****P < 0.0001; ns, not significant.

**Figure S5.**
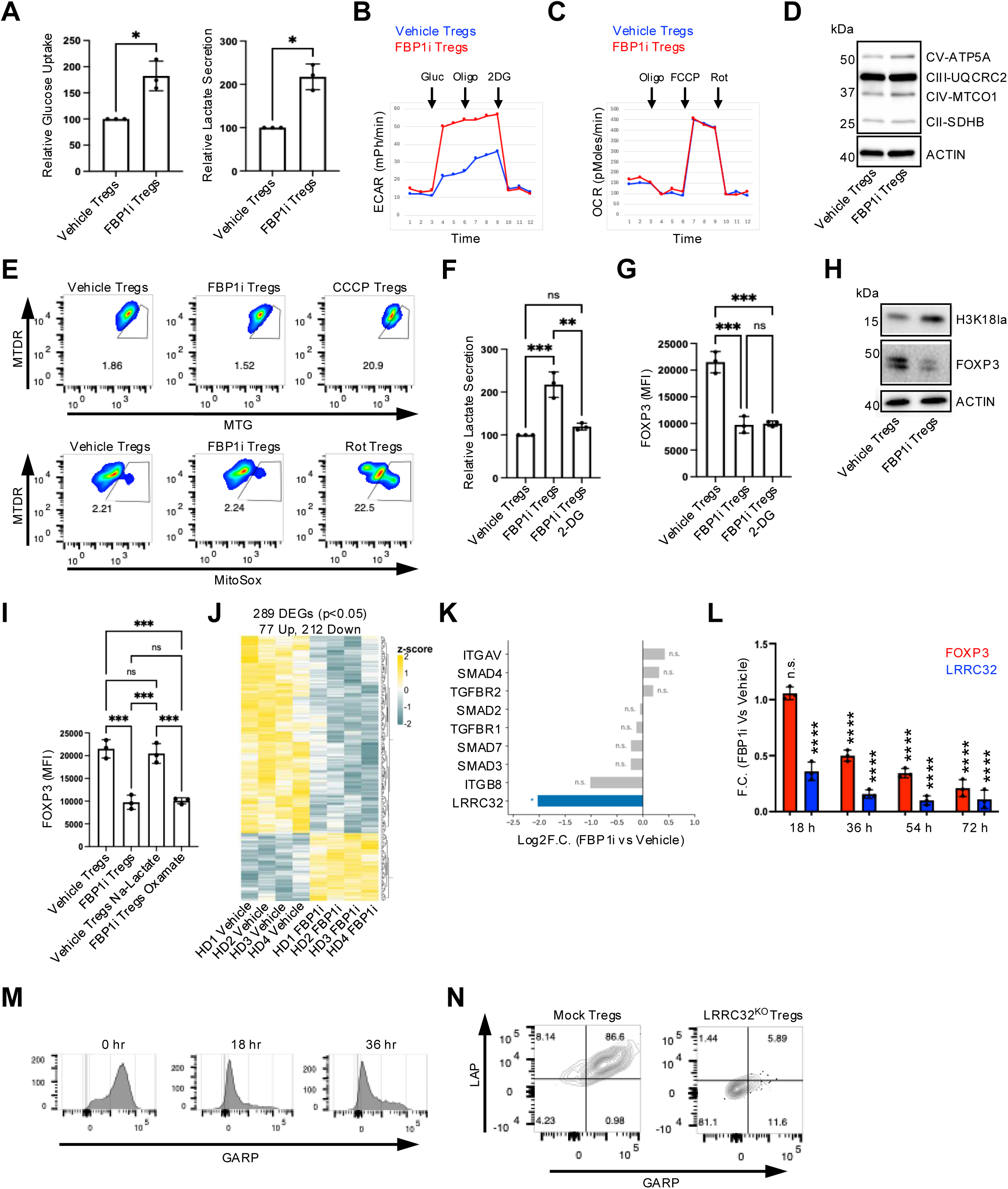
FBP1 inhibition induces metabolic remodeling, and GARP loss precedes FOXP3 destabilization. Related to Figure 2. (**A**) Relative glucose uptake and lactate secretion in vehicle– and FBP1i-treated Tregs (Welch’s t-test). **(B)** Extracellular acidification rate (ECAR) during glycolytic stress testing of vehicle– and FBP1i-treated Tregs; glucose (Gluc), oligomycin (Oligo), and 2-deoxyglucose (2-DG). **(C)** Oxygen consumption rate (OCR) in vehicle– and FBP1i-treated Tregs following sequential addition of oligomycin, FCCP, and rotenone (Rot). **(D)** Immunoblot analysis of representative oxidative phosphorylation complex subunits in vehicle– and FBP1i-treated Tregs. **(E)** Representative flow cytometry analysis of mitochondrial mass (MitoTracker Green, MTG), membrane potential (MitoTracker Deep Red, MTDR), and mitochondrial ROS (MitoSOX) in vehicle– and FBP1i-treated Tregs; CCCP– and rotenone-treated cells are shown as controls. **(F)** Relative lactate secretion following the indicated treatments (one-way ANOVA). **(G)** FOXP3 expression following the indicated treatments (one-way ANOVA). **(H)** Immunoblot analysis of H3K18 lactylation (H3K18la) and FOXP3 following FBP1i. (**I)** FOXP3 expression following modulation of lactate production or exposure to exogenous lactate (one-way ANOVA). **(J)** Heatmap of the 289 genes differentially expressed (P < 0.05) after 18 hr of FBP1i (77 upregulated, 212 downregulated). **(K)** Log_2_ fold change of TGF-β pathway components (TGFBR1, TGFBR2, SMAD2, SMAD3, SMAD4, SMAD7, ITGAV, ITGB8, LRRC32) after FBP1i. **(L)** Time-course analysis of FOXP3 and LRRC32 expression following FBP1 inhibition, expressed as fold change relative to vehicle-treated cells (Welch’s t-test). **(M)** Representative flow cytometry histograms showing GARP expression at 0, 18, and 36 hr following FBP1 inhibition. **(N)** Representative flow cytometry plots showing GARP and LAP expression in mock and LRRC32-deficient Tregs. *P < 0.05, **P < 0.01, ***P < 0.001, ****P < 0.0001; ns, not significant.

**Figure S6.**
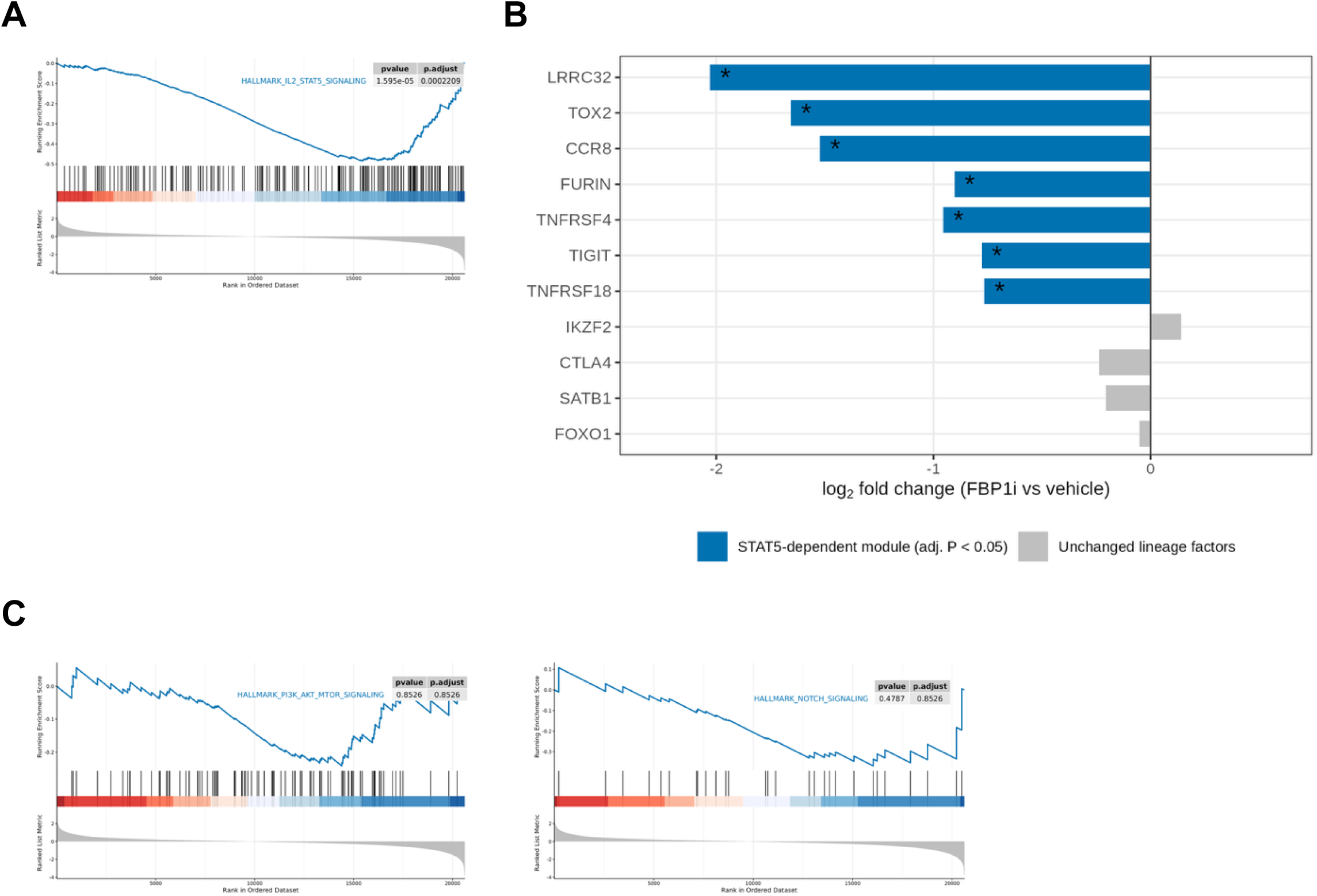
STAT5-dependent transcriptional output is selectively depleted upon FBP1i treatment, while unrelated T-cell signaling programs are preserved. Related to Figure 2. (**A**) Gene set enrichment analysis (GSEA) of the hallmark IL-2/STAT5 signaling gene set in FBP1i-treated versus vehicle-treated Tregs. The running enrichment score is shown across the gene list ranked by log₂ fold change; tick marks indicate the position of set genes along the ranked list. NES = −1.66, FDR = 2.2 × 10⁻⁴. **(B)** Log₂ fold change (FBP1i vs vehicle) of the STAT5-dependent activation/identity module (blue; all adj. P < 0.05) and of core Treg lineage-specification factors (grey; not significant). Asterisks indicate adjusted P < 0.05. **(C)** GSEA of the hallmark PI3K/AKT/mTOR signaling gene set (NES = −0.78, FDR = 0.89) and Notch signaling gene set (NES = −0.99, FDR = 0.72). Genes were ranked by log₂ fold change (FBP1i vs vehicle); gene sets were tested against the MSigDB Hallmark collection (gene-set size 15–500); FDR was controlled using the Benjamini–Hochberg method. n = 4 biological replicates per group.

**Figure S7.**
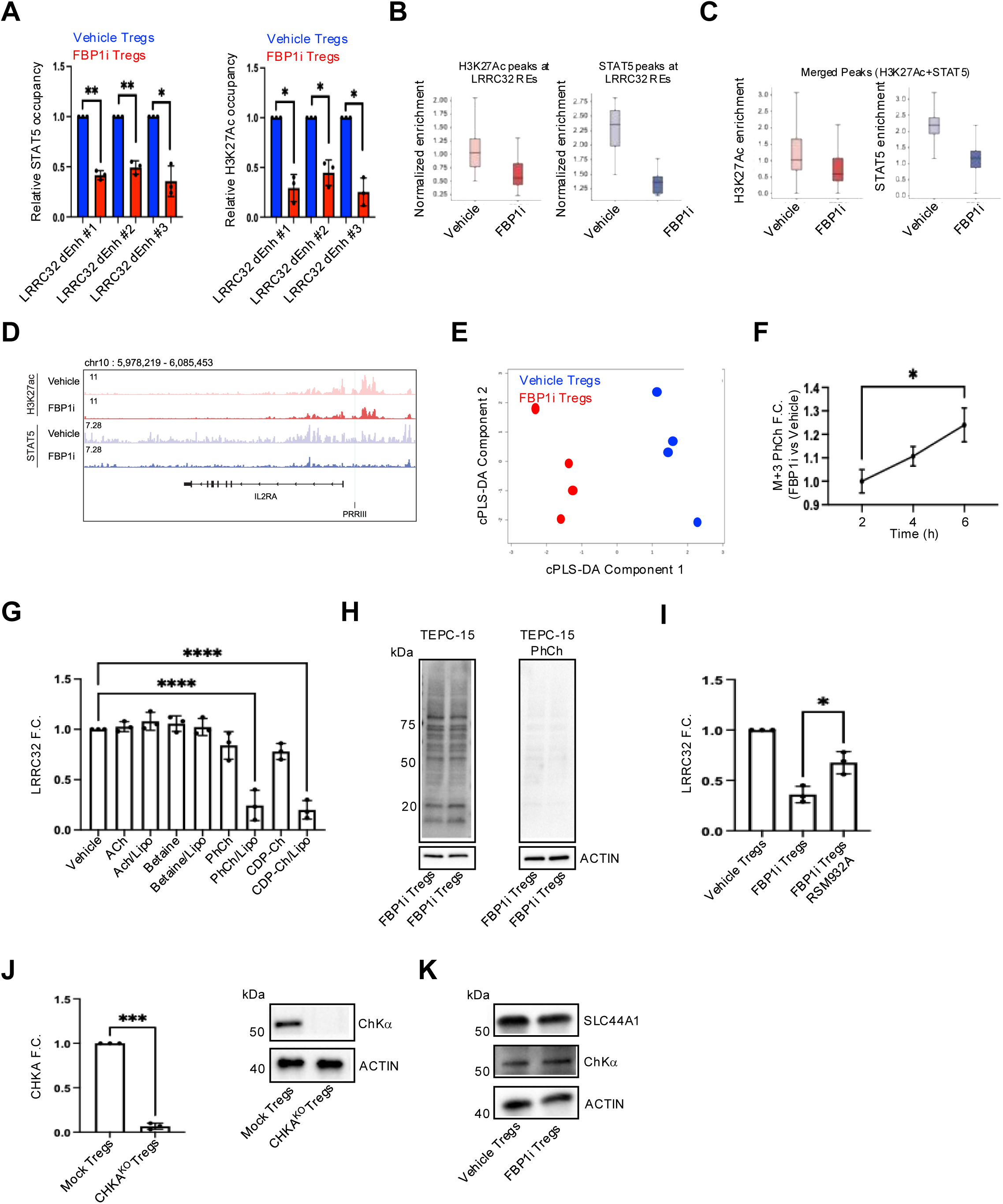
FBP1-dependent Ch metabolism regulates STAT5 occupancy and LRRC32 expression. Related to Figure 3. (**A**) CUT&RUN-qPCR of H3K27ac and STAT5 occupancy at the indicated LRRC32 regulatory elements in vehicle– and FBP1i-treated Tregs (Welch’s t-test). Normalized enrichment of H3K27ac and STAT5 at Treg-specific LRRC32 regulatory elements (REs) **(B)** and at merged genomic regions co-occupied by H3K27ac and STAT5 **(C)** in vehicle– and FBP1i-treated Tregs. **(D)** Genome-browser tracks showing H3K27ac and STAT5 CUT&RUN signal at the canonical STAT5 target locus IL2RA (Ch10:5,978,219–6,085,453) in vehicle– and FBP1i-treated Tregs. PRRIII: positive regulatory region III. **(E)** Sparse partial least-squares discriminant analysis (sPLS-DA) of metabolomic profiles from vehicle– and FBP1i-treated Tregs (n = 4 paired donors). **(F)** Time-course ¹³C₃-choline tracing showing fold change in M+3 PhCh abundance in FBP1i- relative to vehicle-treated Tregs (Welch’s t-test). **(G)** Relative LRRC32 expression in Tregs treated with the indicated Ch metabolites, including phosphocholine (PhCh) and CDP-choline (CDP-Ch), with or without Lipofectamine (Lipo) (Welch’s t-test). **(H)** Immunoblot analysis using the TEPC-15 antibody in the presence or absence of excess free PhCh. **(I)** Relative LRRC32 expression in vehicle– and FBP1i-treated mock or CHKA-deficient Tregs (Welch’s t-test). **(J)** Relative CHKA expression and immunoblot validation of ChKα depletion following CRISPR/Cas9-mediated CHKA deletion. **(K)** Immunoblot analysis of the choline transporter SLC44A1 and ChKα in vehicle– and FBP1i-treated Tregs. *P < 0.05, **P < 0.01, ***P < 0.001, ****P < 0.0001; ns, not significant.

**Figure S8.**
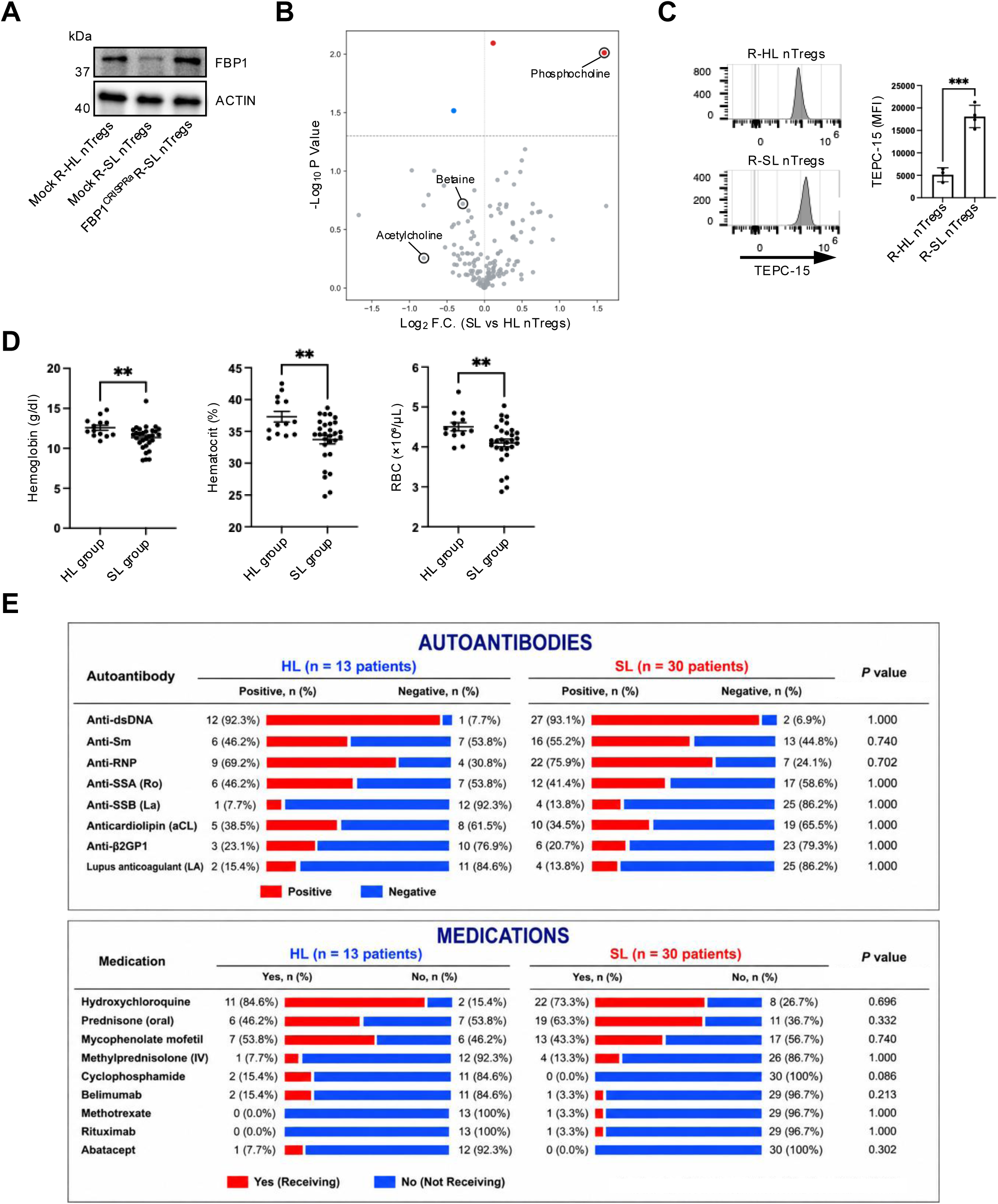
Molecular and clinical features associated with the SL nTreg endotype. Related to Figure 4. (**A**) Immunoblot validation of FBP1 upregulation following CRISPRa-mediated FBP1 activation in R-SL nTregs. **(B)** Volcano plot showing metabolite differences between R-SL (n = 4) and R-HL (n = 3) nTregs; phosphocholine, betaine, and acetylcholine are indicated (one-tailed unpaired Student’s t-test). **(C)** Representative flow cytometry histograms of protein phosphocholination detected with the TEPC-15 antibody in R-HL and R-SL nTregs. Quantification of TEPC-15 staining (MFI) is shown (Welch’s t-test). **(D)** Hemoglobin, hematocrit, and red blood cell (RBC) counts in patients with the HL (n = 13) and SL (n = 30) endotypes (Mann–Whitney U test). **(E)** Autoantibody frequencies and medication exposures in patients from the cross-sectional cohort (Fisher’s exact test). *P < 0.05, **P < 0.01, ***P < 0.001, ****P < 0.0001; ns, not significant.

**Figure S9.**
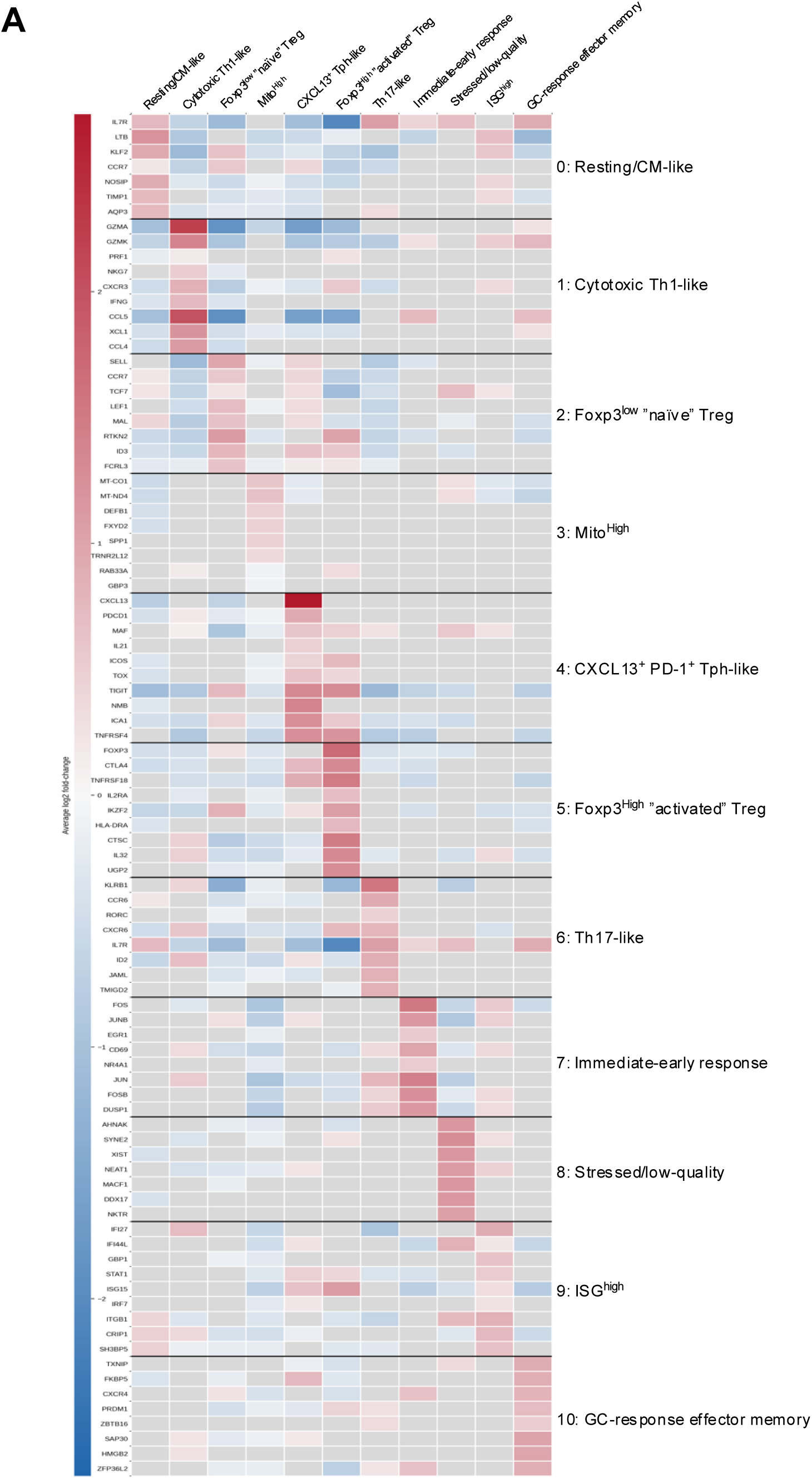
Characterization of CD4⁺ T-cell subclusters in lupus nephritis kidneys. Related to Figure 4. (**A**) UMAP of CD4⁺ T cells from the Accelerating Medicines Partnership (AMP) lupus nephritis kidney scRNA-seq dataset^86^, resolved into eleven transcriptionally distinct subclusters (SC0–SC10).

**Figure S10.**
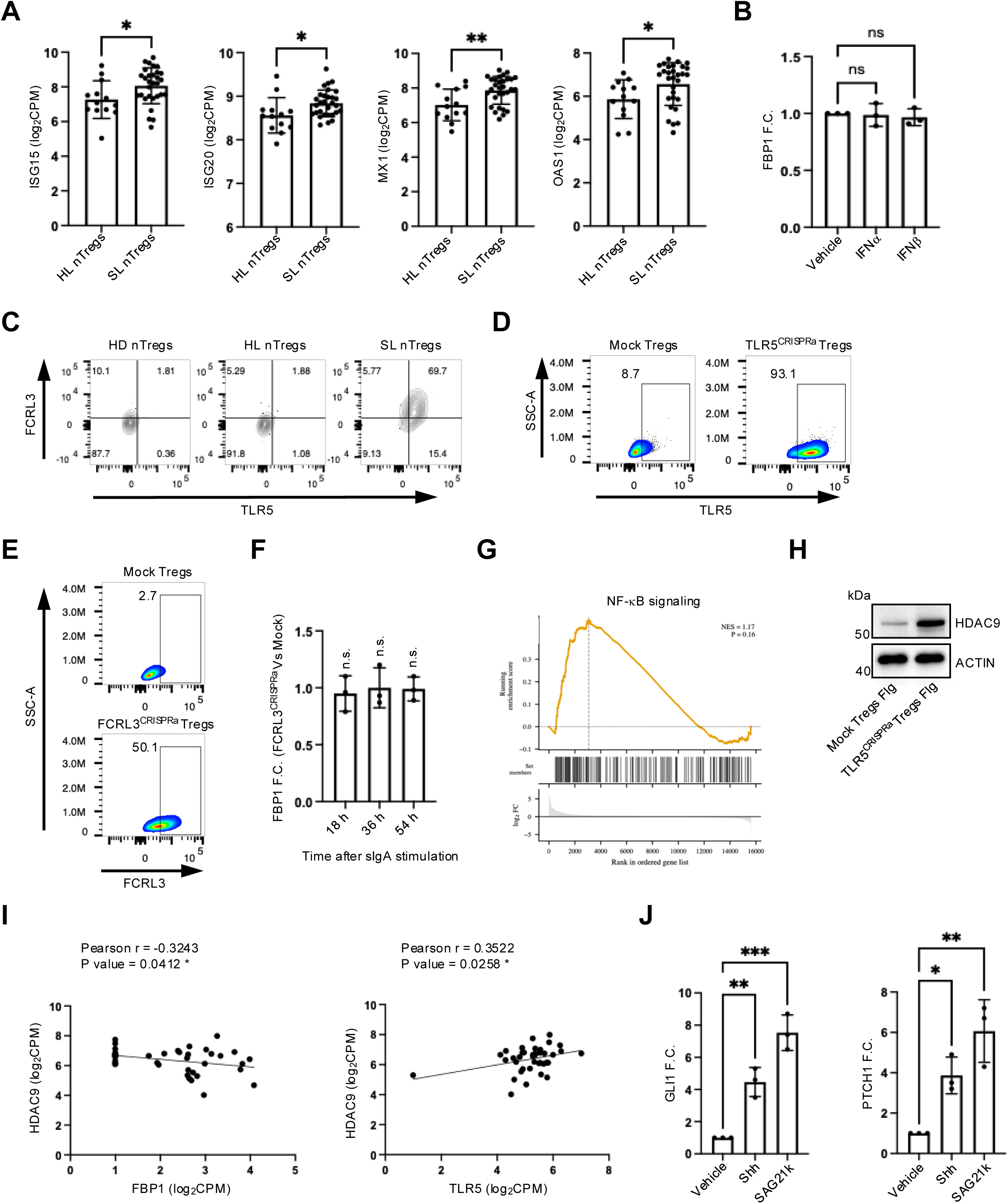
TLR5 and Hh signaling regulate the FBP1^low^ SL nTreg state. Related to Figure 5. (**A**) Expression of the indicated interferon-stimulated genes (ISG15, ISG20, MX1, and OAS1) in HL and SL nTregs (Welch’s t-test). **(B)** Relative FBP1 expression in Tregs following treatment with the indicated type I interferons (one-way ANOVA). **(C)** Representative flow cytometry plots showing TLR5 and FCRL3 expression in HD, HL, and SL nTregs. **(D)** Representative flow cytometry histograms confirming TLR5 upregulation in TLR5^CRISPRa^ relative to mock-control Tregs. **(E)** Representative flow cytometry histograms confirming FCRL3 upregulation in FCRL3^CRISPRa^ relative to mock-control Tregs. **(F)** Time-course analysis of FBP1 expression in mock and FCRL3^CRISPRa^ Tregs following sIgA stimulation in the absence of TCR stimulation, expressed as fold change relative to mock controls (Welch’s t-test). **(G)** Gene set enrichment analysis (GSEA) of the log₂ fold change–ranked transcriptome showing enrichment of NF-κB signaling in Flg-stimulated TLR5^CRISPRa^ Tregs relative to mock controls. **(H)** HDAC9 expression in TLR5^CRISPRa^ and mock-control Tregs following Flg stimulation. **(I)** Correlations of HDAC9 expression with FBP1 and TLR5 expression in nTregs from patients with SLE. **(J)** Relative expression of the canonical Hh target genes GLI1 and PTCH1 following treatment with vehicle, Sonic Hedgehog (Shh), or the Smoothened agonist SAG21k (one-way ANOVA). *P < 0.05, **P < 0.01, ***P < 0.001, ****P < 0.0001; ns, not significant.

